# Deformed algebra for non-additive species interactions: a step-by-step theory, from functional responses to chaos, tested on Gause’s *Paramecium* experiments

**DOI:** 10.64898/2026.12.17.774873

**Authors:** Kleber C. Mundim, Bruna P. Mundim

## Abstract

Population models usually treat the effects of multiple competitors or predators on a focal population as additive. We relax this assumption with the deformed sum *x* ⊕_*d*_ *y* = *x* + *y* + *d xy*, whose single dimensionless parameter *d* describes super-additive (*d >* 0) or sub-additive (*d* < 0) aggregation of positive effects and recovers ordinary addition at *d* = 0. We first develop the theory step by step. The same rule yields a non-additive Lotka–Volterra competition model for two or more species; a survival function, *S*_*d*_(*x*) = (1 + *dx*)^−1*/d*^, that converts deformed sums of predation pressures into products of survival probabilities and, for *d* > 0, describes gamma-distributed attack rates; and a family of functional responses that contains the capped type I, Ivlev and Holling type II responses at *d* = −1, 0 and 1 and approaches a logarithmic form as *d* → ∞. In two-species competition the deformation leaves the mutual-invasibility conditions unchanged but alters isoclines, equilibrium densities, local stability and transients. Using numerical continuation, Floquet multipliers and Lyapunov exponents, we show that *d* shifts the enrichment-induced Hopf bifurcation of a predator–prey model. In the Hastings–Powell food chain it produces a Hopf bifurcation at *d* = 0.060, a period-doubling bubble over 0.41 < *d* < 0.61, a fold of cycles at *d* = 0.665 and chaos for *d* ≳ 0.69; in four-species competition, sub-additive interactions suppress chaos through a reverse period-doubling cascade that accumulates near *d* = −0.035. We then confront the framework with data at three levels of organisation. In 486 leaf-litter mixtures, departures from additivity were small and constant rather than product-scaled. In five functional-response experiments, the logarithmic limit outperformed both Ivlev and Holling type II for *Gammarus pulex*, whereas two sigmoidal responses lay outside the family. In four of Gause’s experiments with *Paramecium aurelia* and *P. caudatum*, the deformed model improved the fit in two (Δ*AIC* = −5.4 and −18.8), the experiments jointly rejected additivity (*p* < 0.001), and *d* changed sign between low (*d* = −0.72) and high (*d* = 2.46) food supply. Non-additivity is therefore a measurable, context-dependent property of interactions that shapes both abundances and dynamics. A documented Python package supports reuse of the methods.

**Highlights:**

- One rule, *x* ⊕_*d*_ *y* = *x* + *y* + *dxy*, links competition, survival and feeding
- The deformation keeps invasion criteria but changes abundances and transients
- The parameter *d* moves Hopf points and creates or suppresses chaos
- A logarithmic response fits *Gammarus pulex* better than Ivlev or Holling II
- Gause’s *Paramecium* data reject additivity; its sign depends on food supply

## 1 Introduction

Ecological models are built from a small number of mathematical concepts, and one of the most widespread is additivity. In the logistic and Lotka–Volterra (LV) equations, the per-capita growth rate of a species declines linearly with the summed densities of conspecifics and heterospecifics, each weighted by a competition coefficient. In predator–prey models, the captures made by different predators, or of different prey, are summed. Additivity is mathematically convenient and underlies much of coexistence theory, but it is an assumption rather than an ecological law. Whenever the presence of one individual changes how strongly another acts, the combined effect differs from the sum of the separate effects. Interference, resource partitioning, satiation and facilitation during foraging can all produce this outcome.

Evidence for such non-additivity is accumulating across ecology. Higher-order interactions, in which a third species modifies the interaction between two others, have been formally defined and searched for in field and laboratory communities (Billick and Case, 1994; Mayfield and Stouffer, 2017). Theoretical work has shown that they can alter both coexistence and stability (Bairey et al., 2016; Grilli et al., 2017; Levine et al., 2017), and mechanistic analyses indicate that non-additive terms emerge naturally when consumer–resource dynamics are reduced to phenomenological competition models (Letten and Stouffer, 2019). Related phenomena appear under other names: interference between predators (Beddington, 1975; DeAngelis et al., 1975), emergent multiple-predator effects (Sih et al., 1998), synergistic and antagonistic responses to multiple stressors (Folt et al., 1999; Crain et al., 2008), and mixture effects in litter decomposition (Gartner and Cardon, 2004). In pharmacology and ecotoxicology, departures from additivity are quantified relative to explicit reference models such as Bliss independence (Bliss, 1939) and Loewe additivity (Rodea-Palomares et al., 2015).

Despite this breadth, ecological models usually represent non-additivity case by case. They add extra interaction terms, nonlinear functional responses or modified self-limitation, as in the *θ*-logistic competition model (Gilpin and Ayala, 1973). Each of these adds parameters whose meaning is specific to the model, which makes it difficult to compare the strength of non-additivity between systems or experimental conditions. What is missing is a single, dimensionless measure of how far the combined effect of interacting components departs from additivity, embedded in dynamical models in a way that keeps the classical models as exact special cases.

Deformed algebras offer such a measure. The deformed sum, introduced in non-extensive statistical mechanics as the *q*-sum (Tsallis, 1988; Nivanen et al., 2003; Borges, 2004), generalises ordinary addition through a single parameter and reduces to it when the parameter vanishes. We write it as *x* ⊕_*d*_ *y* = *x* + *y* + *d xy*. When both effects are positive, their aggregation is super-additive for *d >* 0 and sub-additive for *d <* 0, and ordinary addition is recovered at *d* = 0. The operation is commutative and associative and can be interpreted as a generalisation of statistical independence (Matsuzoe and Wada, 2015). When its arguments are probabilities and *d* = −1, it becomes the Bliss independence rule *x* + *y* − *xy*, which links it to the reference model already used for mixtures. Deformation parameters of this kind have proved interpretable in chemical kinetics, where the deformed Arrhenius law describes deviations from exponential temperature dependence with one additional parameter (Aquilanti et al., 2010), and generalised growth laws inspired by the same formalism have been applied to two-species population dynamics (Ribeiro et al., 2014).

This paper develops the theory of the deformed sum for population ecology and tests it against data. It has four aims. First, we present the mathematical derivations in full. No steps are omitted, and each analytical result is paired with its ecological interpretation, so that biologists, physicists and mathematicians can apply and critically evaluate the framework. Second, we show that a single algebraic rule generates three analytical tools: a formulation of non-additive competition, a survival function and a family of functional responses, in all of which *d* has the same interpretation. Third, we investigate how *d* governs population and community dynamics by mapping its effects on equilibria, oscillations, bifurcations and chaos. Fourth, we confront the framework with data at three increasing levels of organisation, asking three questions. (i) Does the deformed sum describe the combined effect of species mixtures in a static system (leaf-litter decomposition)? (ii) Does the family of deformed functional responses describe predator feeding experiments better than the classical forms? (iii) Does the deformed LV model describe Gause’s classical competition experiments between *Paramecium aurelia* and *P. caudatum* better than the classical LV and *θ*-logistic models, and is *d* a stable property of the species pair or does it vary among experimental conditions?

We are equally explicit about the boundaries of our novelty. Deformed algebra does not supplant classical ecological theory; every model formulated here remains a system of ordinary differential equations amenable to standard analytical techniques, and several of the resulting functional forms are already well established in the ecological literature. Our core contribution is to unify these disparate tools under a single parameter carrying a consistent ecological meaning, and to show that this parameter can be estimated from data.

The paper proceeds from theory to application. Section 2 introduces the deformed sum and derives the survival function and the functional responses. Box 1 (Section 3) summarises the concepts of stability, oscillations and chaos used later. Section 4 formulates the models, Section 5 describes the numerical and statistical methods, and Section 6 presents the results, first for the model dynamics (Sections 6.1–6.3) and then for the three empirical tests (Sections 6.4–6.8). Readers interested mainly in the empirical application can read Sections 2.1–2.3 and 4.1 and then go directly to Section 6.4. Appendix A collects the formal properties of the deformed sum and of the deformed competition model, and Appendices B–D provide a glossary, a worked example and a short guide to the software.

## 2 The deformed sum, step by step

### 2.1 A motivating example

Assume that two stressors, for example a pesticide and a temperature increase, each reduce the growth of a population. Alone, the pesticide reduces growth by *x* = 0.20 (20%) and the temperature by *y* = 0.30. What is their joint effect?

- If the effects simply add, the joint reduction is *x* + *y* = 0.50.
- If the two stressors reinforce each other (synergy), the joint effect is larger, say 0.56.
- If they partly overlap (antagonism), it is smaller, say 0.44.

The difference from additivity, ±0.06 here, is what we want to describe with a single number. The simplest way to do so is to add a term proportional to the product of the two effects:

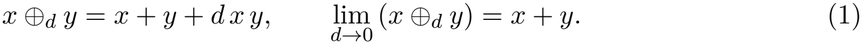

With *x* = 0.2 and *y* = 0.3, the product is *xy* = 0.06. A value *d* = 1 gives 0.56 (synergy), *d* = −1 gives 0.44 (antagonism) and *d* = 0 gives the ordinary sum 0.50.

Why a product? Because it is the simplest term that (i) vanishes when either effect is absent, so that a single stressor acts as usual, and (ii) is symmetric in *x* and *y*. The term *d xy* has three properties that matter ecologically. It is *interactive*, because it depends jointly on *x* and *y*. It is *scale-dependent*, because it grows with the product of their magnitudes, so that departures from additivity are negligible when either contribution is small and important when both are large. It is *directional*, because the sign of *d* determines whether the combined effect exceeds or falls short of the ordinary sum. The product form therefore makes a testable prediction: departures from additivity should be largest when both effects are large.

### 2.2 Three readings of d

Because *x* and *y* in our applications are dimensionless (scaled by carrying capacity or by a maximum rate), *d* is dimensionless too. It can therefore be compared between species, experiments and environments.

### 2.3 The deformed sum behaves like an ordinary sum

Equation (1) has the algebraic properties we expect of a sum. It is:

- **Commutative:** *x* ⊕_*d*_ *y* = *y* ⊕_*d*_ *x*.
- **Associative:** (*x* ⊕_*d*_ *y*) ⊕_*d*_ *z* = *x* ⊕_*d*_ (*y* ⊕_*d*_ *z*). To verify this, expand both sides. Each equals *x* + *y* + *z* + *d*(*xy* + *xz* + *yz*) + *d*^2^*xyz*.
- **Neutral element:** 0, since *x* ⊕_*d*_ 0 = *x*.

Associativity matters because it means that the order in which several effects are combined does not matter. This is what allows the extension to many species (Section 4.2).

The key identity is obtained by multiplying Eq. (1) by *d* and adding 1:

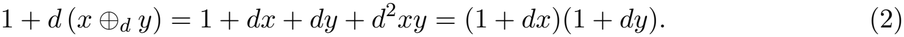

In words, the quantity 1+*d*×(effect) multiplies when effects combine. Applying Eq. (2) repeatedly gives the version for *n* terms,

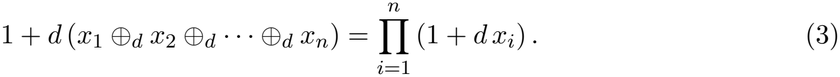

Taking logarithms turns products into sums, ln [1 + *d* (*x* ⊕_*d*_ *y*)] = *ln*(1+*dx*)+*ln*(1+*dy*). Dividing by *d* defines the “logarithmic ruler”

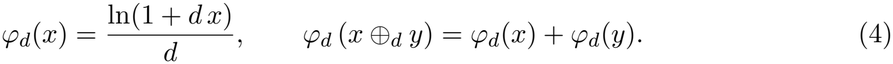

Equation (4) shows that the deformed sum is ordinary addition measured on a distorted scale. If we measure effects with the ruler *φ*_*d*_ instead of directly, they add up. Mathematicians call *φ*_*d*_ an isomorphism. As *d* → 0, ln(1 + *dx*)*/d* → *x* (because ln(1 + *ε*) ≈ *ε* for small *ε*), and the ruler becomes the identity. For readers from statistical physics, Eq. (1) is the *q*-sum of non-extensive statistics with entropic index *q*_*T*_ = 1 − *d*; for probabilities, *d* = −1 gives Bliss independence (Appendix A.1).

#### Domain

The logarithm requires 1 + *d x >* 0. For *d >* 0 and non-negative effects this always holds. For *d <* 0 it requires *x <* 1*/*|*d*|. All applications must stay inside this domain, and in fitted models it bounds the admissible values of *d* (for effects of order one, approximately *d >* −1). Inside the domain the deformed sum increases monotonically in both arguments; its only critical point, a saddle at *x* = *y* = −1*/d*, lies on the boundary of the domain (Appendix A.2, Fig. A1).

### 2.4 Deformed survival

Let *x* ≥ 0 be a pressure, for example the expected number of attacks a prey individual receives. In classical models, the probability of escaping all attacks is *e*^*−x*^ (the zero term of a Poisson distribution). Two independent pressures *x* and *y* then give *e*^*−x*^*e*^*−y*^ = *e*^−(*x*+*y*)^: pressures add and survival probabilities multiply.

What survival function plays this role when pressures combine by the deformed sum? We look for *S* such that *S*(*x*) *S*(*y*) = *S* (*x* ⊕_*d*_ *y*). Taking logarithms gives ln *S* (*x* ⊕_*d*_ *y*) = *lnS*(*x*) + *lnS*(*y*): the function ln *S* must turn ⊕_*d*_ into +. By Eq. (4), *φ*_*d*_ does exactly this, so the natural choice is ln *S* = −*φ*_*d*_, which gives

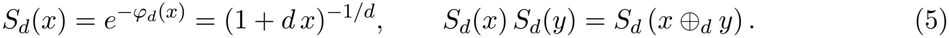

As *d* → 0, *S*_*d*_(*x*) → *e*^*−x*^, the classical case. (Among continuous functions, the solutions are ln *S* = −*c φ*_*d*_ for a constant *c >* 0, a standard result on Cauchy’s functional equation; we fix *c* = 1 so that *S*_*d*_ has the same initial slope as *e*^*−x*^, that is, 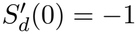.)

#### A mechanistic interpretation for *d >* 0

Suppose prey individuals, or the predators they meet, differ in how risky they are. The pressure on a given individual is then *x G*, where *G* varies among individuals with mean 1. If *G* follows a gamma distribution with variance *d*, its density is *g*(*G*) = *G*^*k−*1^*e*^*−kG*^*k*^*k*^*/*Γ(*k*), with shape *k* = 1*/d*. The average survival is

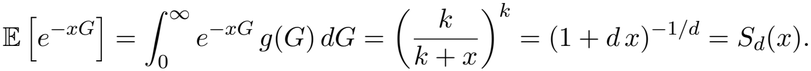

This is the negative-binomial escape function of May (1978) for aggregated parasitoid attacks, with aggregation parameter *k* = 1*/d*. Positive *d* is therefore the squared coefficient of variation (*CV* ^2^) of risk among individuals. For example, *d* = 0.25 means a coefficient of variation of 50%. Heterogeneity makes the combined effect of two pressures larger than the sum on the *φ*_*d*_ scale, which is why the deformed sum appears.

For *d <* 0, *S*_*d*_(*x*) = (1 − |*d*| *x*)^1*/*|*d*|^ reaches zero at *x* = 1*/*|*d*| and is set to zero beyond it. It describes pressures that eliminate survivors abruptly, for example a fixed number of available refuges. For −1 *< d <* 0 survival declines ever faster towards this threshold; for *d* = −1 it declines linearly; and for *d <* −1 the exponent 1*/*|*d*| is smaller than one, so survival first declines slowly and then drops steeply to zero at the threshold.

### 2.5 A family of functional responses

A functional response describes how much a predator eats as prey density, *N*, varies. Two parameters shape it: the attack rate, *a*, which sets the slope at low prey density, and the handling time, *h*, so that the maximum intake rate is 1*/h*. We define

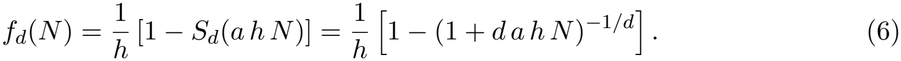

The interpretation is that 1*/h* is the maximum rate, and 1 − *S*_*d*_(*ahN*) is the fraction of that maximum achieved, which increases with the dimensionless prey “pressure” *ahN* .

#### Initial slope

For small *N*, (1 + *ε*)^−1*/d*^ ≈ 1 − *ε/d*, so 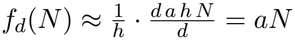. Every member of the family has the same initial slope *a*.

#### Special cases

Substituting particular values of *d* in Eq. (6) gives the classical responses (Table 2).

**Table 1.** Interpretation of the deformation parameter *d*.

| Value of *d* | Name | Meaning | Example |
|---|---|---|---|
| *d* > 0 | super-additive | the whole is more than the sum | synergistic stressors; dense mixed cultures producing extra waste |
| *d* = 0 | additive | classical models | — |
| *d* < 0 | sub-additive | the whole is less than the sum | overlapping demands on an already depleted resource |

**Table 2.**
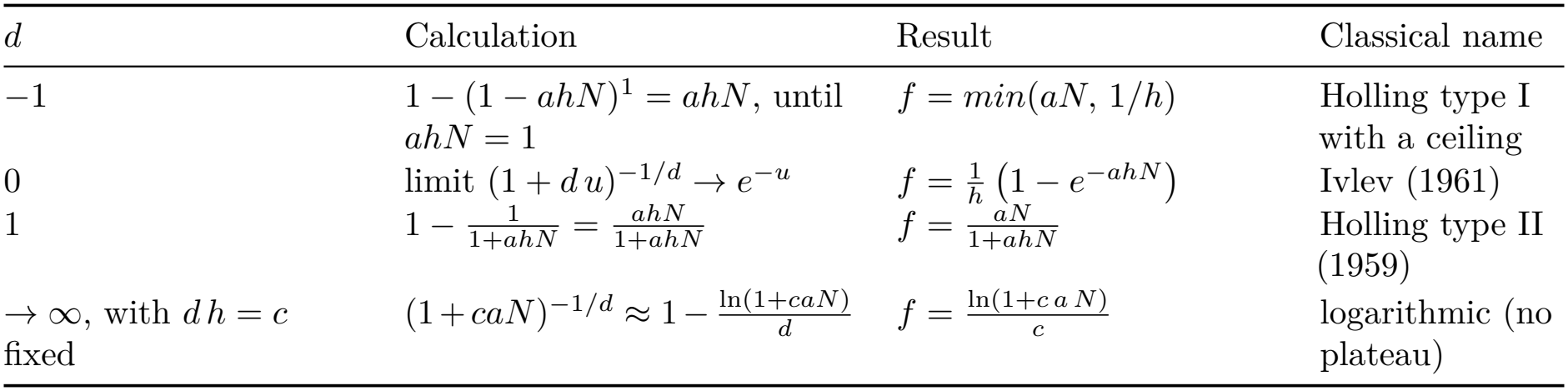
Special cases of the deformed functional response, Eq. (6).

The curves in this family differ in how they level off as prey density increases (Fig. 1). The type I response reaches a plateau abruptly, the Ivlev and Holling type II responses approach it more gradually, with Holling type II levelling off most slowly, and intake continues to rise in the logarithmic limit. When *d <* −1, intake rises at a slightly increasing rate before abruptly reaching its maximum of 1*/h* at a prey density of *N* = 1*/* (|*d*|*ah*). These are the only curves in the family that bend upward. They still have an initial slope of *a*, whereas a type III response has an initial slope of zero. This upward curvature explains why fitting the family to sigmoidal data drives *d* below −1 (Section 6.5).

**Fig. 1.**
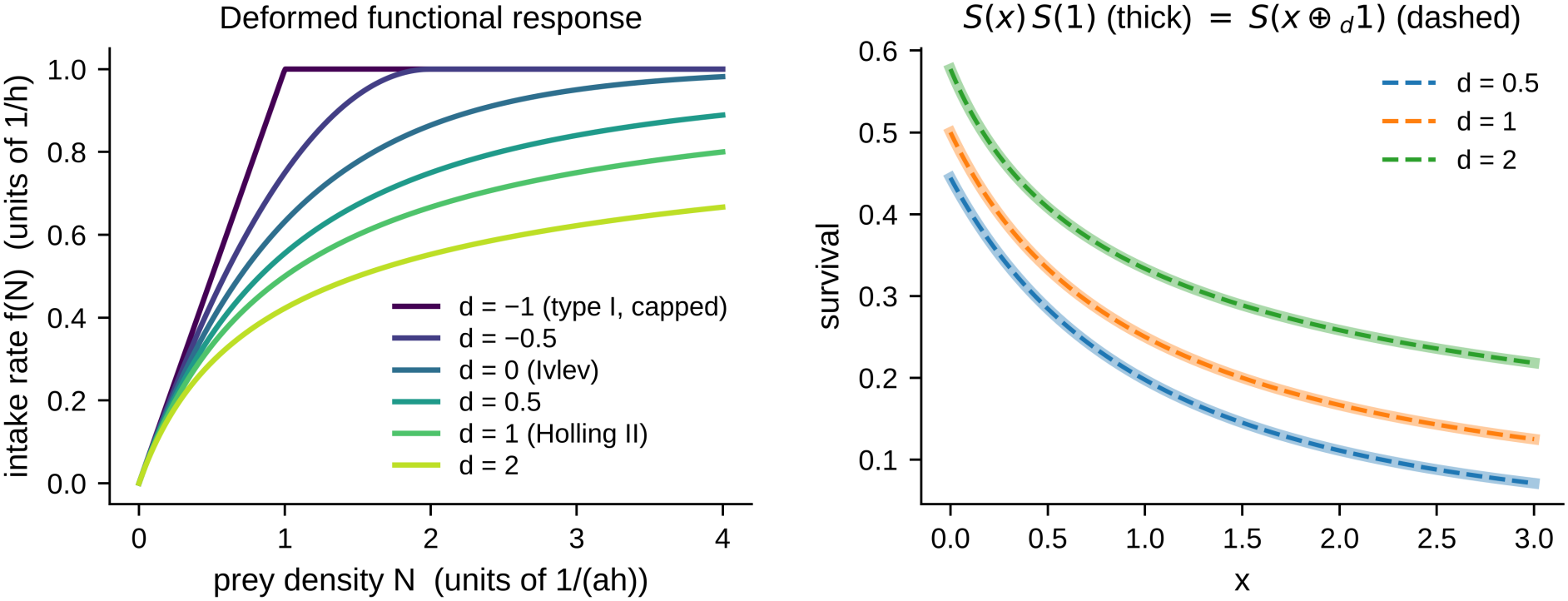
Left: the deformed functional response, Eq. (6), for several values of *d* (*a* = *h* = 1). Right: numerical check of the product rule *S*_*d*_(*x*) *S*_*d*_(1) = *S*_*d*_ (*x* ⊕_*d*_ 1), Eq. (5).

## 3 Box 1 — A short guide to stability, oscillations and chaos

**Equilibrium and linearisation**. An equilibrium is a state where all populations stop changing. Its stability is judged by small perturbations. Near the equilibrium, the dynamics of a perturbation **u** are approximately linear, *d***u***/dt* = **Ju**, where **J** is the Jacobian matrix: entry *J*_*ij*_ is the change in the growth of population *i* per unit change in population *j*. The perturbation is a combination of terms *e*^*λt*^, where the *λ* are the eigenvalues of **J**.

**Reading the eigenvalues**. If all *λ* have negative real parts, perturbations decay and the equilibrium is stable. If the *λ* are real, decay is monotonic (a node). If they are complex, *λ* = *µ* ± *iω*, populations oscillate with period 2*π/ω* while the amplitude decays as *e*^*µt*^ (a focus: damped oscillations). If any real part is positive, the equilibrium is unstable. The characteristic return time, *T*_*R*_ = 1*/* |max_*k*_ *Re λ*_*k*_|, measures how quickly a small perturbation decays.

**Two species**. For a 2 × 2 Jacobian, the eigenvalues are 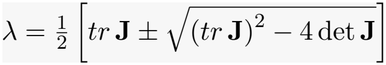. The equilibrium is stable when *tr* **J** *<* 0 and det **J** *>* 0. In competition both off-diagonal entries are negative, so the discriminant is positive and oscillations are impossible (Appendix A.5). In predator–prey systems they have opposite signs, and oscillations are possible.

**Hopf bifurcation**. When a parameter changes so that a pair of complex eigenvalues crosses the imaginary axis (*µ* changes sign), a stable focus turns into an unstable one surrounded by a limit cycle: sustained oscillations of fixed amplitude. This is the mechanism of the paradox of enrichment (Rosenzweig, 1971).

**Periodic orbits and Floquet multipliers**. The stability of a cycle is judged by following a small perturbation around one full period. This defines a matrix (the monodromy matrix) whose eigenvalues are the Floquet multipliers. One multiplier always equals 1 (a shift along the cycle). The cycle is stable if the others have modulus below 1. When a multiplier passes through −1, the cycle doubles its period: the orbit now needs two loops to close (period doubling). A sequence of period doublings, with intervals shrinking by Feigenbaum’s factor *δ* ≈ 4.67, is a classical route to chaos. When a multiplier passes through +1, a stable and an unstable cycle can collide and disappear (a fold, or saddle-node bifurcation of cycles). **Chaos and Lyapunov exponents**. Chaos is bounded, non-periodic dynamics with sensitive dependence on initial conditions. Two nearby trajectories separate on average as 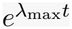, where *λ*_max_ is the largest Lyapunov exponent. *λ*_max_ *<* 0 indicates convergence to an equilibrium, *λ*_max_ = 0 a cycle and *λ*_max_ *>* 0 chaos.

**Why two variables are not enough**. By the Poincaré–Bendixson theorem, trajectories of a continuous, autonomous two-variable system can only approach equilibria, cycles or chains of equilibria. Chaos requires at least three interacting variables, discrete time, time delays or periodic forcing (May, 1976; Strogatz, 2015).

## 4 Models

### 4.1 Two-species competition

Let *N*_1_ and *N*_2_ be the densities of two competitors with intrinsic growth rates *r*_*i*_, carrying capacities *K*_*i*_ and competition coefficients *α*_*ij*_. For species *i* competing with species *j* (*i, j* = 1, 2, *i*≠ *j*), we write the intraspecific and interspecific components of competition as

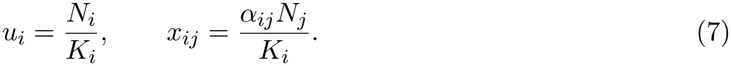

The classical per-capita growth rate is *r*_*i*_ (1 − *u*_*i*_ − *x*_*ij*_). Replacing the sum by the deformed sum gives

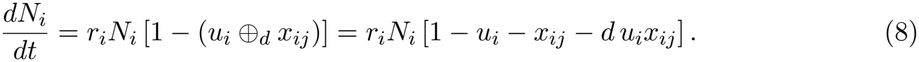

The model reduces exactly to classical LV competition when *d* = 0, and *d* is dimensionless because both components are fractions of carrying capacity. The extra term −*r*_*i*_*N*_*i*_ *d u*_*i*_*x*_*ij*_ is proportional to 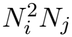 and therefore acts as a higher-order interaction. It matters only when both species are abundant and vanishes when either species is rare. Consequently, the invasion growth rate of each species at the other’s monoculture equilibrium is identical to that of the LV model, and so are the classical mutual-invasibility conditions for coexistence. The deformation changes the zero-growth isoclines from straight lines to hyperbolae, shifts equilibrium densities and modifies local stability and transient dynamics (Appendix A.3–A.5; Figs. A2 and A3). Because both off-diagonal Jacobian entries are negative, the eigenvalues at any equilibrium are real for every *d*: the deformed competition model cannot oscillate (Box 1; Appendix A.5).

### 4.2 Many competing species

By associativity, the total pressure on species *i* from all species *j* = 1, …, *n* (including itself, with *α*_*ii*_ = 1) is the deformed sum of all terms *x*_*ij*_ = *α*_*ij*_*N*_*j*_*/K*_*i*_, so that *x*_*ii*_ = *u*_*i*_. Applying Eq. (3) gives

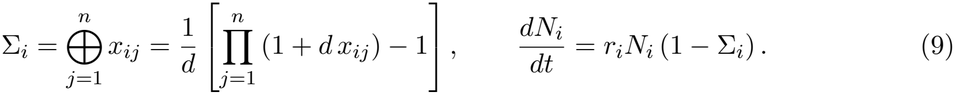

For *n* = 2, Eq. (9) is Eq. (8). Expanding the product shows what the deformation adds:

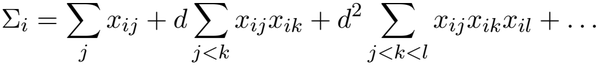

These are higher-order interactions: the effect of species *j* on *i* depends on the abundance of species *k*. In the general literature such terms need many new coefficients (Bairey et al., 2016; Grilli et al., 2017). Here they are fixed by the pairwise coefficients and one parameter *d*.

### 4.3 Predator–prey with the deformed sum in the prey equation

The most direct analogue of Eq. (8) for predation combines self-limitation of the prey, with density *N*, and predation pressure from a predator with density *P* :

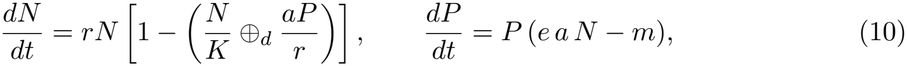

where *e* is the conversion efficiency and *m* the predator mortality rate. At the interior equilibrium the brackets vanish. Differentiating, the Jacobian has

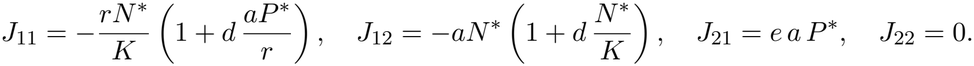

Inside the domain, *J*_11_ *<* 0 and *J*_12_ *<* 0 *< J*_21_. Therefore *tr* **J** = *J*_11_ *<* 0 and det **J** = −*J*_12_*J*_21_ *>* 0, and the equilibrium is always stable. It is a focus (damped oscillations) when (*tr* **J**)^2^ *<* 4 det **J** and a node otherwise (a worked example is given in Appendix C). Equation (10) therefore cannot generate sustained oscillations. For that, the deformation must act on the predator’s intake.

### 4.4 Predator–prey with the deformed functional response

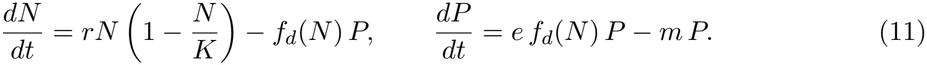

For *d* = 1 this is the Rosenzweig–MacArthur model. The equilibrium prey density solves *e f*_*d*_ (*N*^*∗*^) = *m*: the predator’s intake must balance its mortality. It does not depend on *K*. The predator density is then *P*^*∗*^ = *rN*^*∗*^ (1 − *N*^*∗*^*/K*) */f*_*d*_ (*N*^*∗*^). Because *J*_22_ = 0 at equilibrium, stability is decided by the sign of

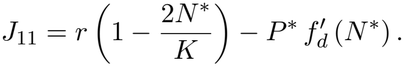

The equilibrium loses stability (Hopf bifurcation) where *J*_11_ = 0, which defines a critical carrying capacity *K*_*H*_(*d*). We used *r* = *a* = *h* = *e* = 1 and *m* = 0.4. For *d* = 1 the classical result *K*_*H*_ = 2*N*^*∗*^ + 1*/*(*ah*) = 7*/*3 is recovered.

### 4.5 A three-species food chain

Following Hastings and Powell (1991), we write the scaled densities of the resource, consumer and top predator as *x, y* and *z* (these are state variables, not the generic arguments of the deformed sum in Section 2):

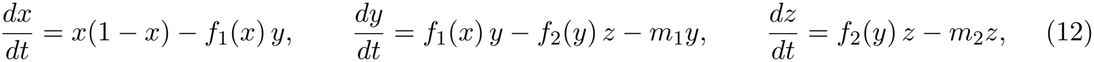

with 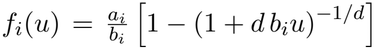. This is Eq. (6) with attack rate *a*_*i*_ and handling time *h*_*i*_ = *b*_*i*_*/a*_*i*_, so that *d* = 1 gives the original model, *f*_*i*_ = *a*_*i*_*u/* (1 + *b*_*i*_*u*). We used their parameters: *a*_1_ = 5, *b*_1_ = 3, *a*_2_ = 0.1, *b*_2_ = 2, *m*_1_ = 0.4, *m*_2_ = 0.01.

### 4.6 Four competing species

We applied Eq. (9) to the four-species system of Vano et al. (2006), which is chaotic for *d* = 0: **r** = (1, 0.72, 1.53, 1.27), *K*_*i*_ = 1 and competition matrix **A** = (*α*_*ij*_),

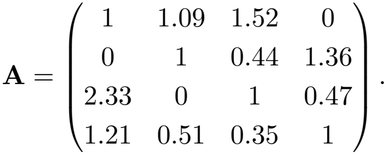

## 5 Methods

### 5.1 Simulation and Lyapunov exponents

Equations (12) and (9) were integrated with a fourth-order Runge–Kutta scheme (Δ*t* = 0.05), vectorised over a grid of *d* values. After discarding a transient (*t* = 3000), we recorded the local maxima of one variable (bifurcation diagrams) and estimated *λ*_max_ with the two-trajectory method of Benettin et al. (1980): initial separation 10^−8^, renormalisation every time unit, averaged over 6000 (food chain) or 20000 (competition) time units. We classified *λ*_max_ *>* 0.002 as chaotic. On the stable period-1 cycles of the food chain (0.1 *< d <* 0.4), where the true value is zero, the estimates stayed within ±0.0004, so the threshold is about five times the numerical noise. Values that are positive but small (for example *λ*_max_ = 0.006 for the food chain at *d* = 1) should be read together with the bifurcation diagrams. Equation (11) was integrated with an adaptive method (LSODA).

### 5.2 Numerical continuation

Continuation follows an equilibrium or a cycle as a parameter changes, using the solution at one value as the starting guess for the next.

- **Equilibria:** at each *d* we solved **F** (**X**) = **0** by Newton’s method and computed the eigenvalues of the Jacobian (central finite differences). Hopf points were located where the real part of a complex pair changed sign.
- **Periodic orbits:** we used single shooting, first with natural-parameter steps and then with pseudo-arclength continuation (below). The unknowns are a point **X**_0_ on the cycle and its period *T*. Newton’s method solves *ϕ* (**X**_0_, *T*) = **X**_0_, where *ϕ* is the solution of the model after time *T*, together with a phase condition (**X**_0_ − **X**_*ref*_) · **F** (**X**_*ref*_) = 0 that fixes the starting point on the cycle. The monodromy matrix *∂ϕ/∂***X**_0_ was obtained by central differences of the flow (tolerances 10^−11^). Its eigenvalues, excluding the trivial one, are the Floquet multipliers. Period doublings were located where a real multiplier crossed −1, and the branch of doubled cycles was continued from there.
- **Pseudo-arclength continuation:** natural-parameter continuation fails at folds, where the branch turns back in *d*. We therefore also treated *d* as an unknown and added the arclength condition **t** · (**Y** − **Y**_*prev*_) = Δ*s*, where **Y** = (**X**_0_, *T, d*) and **t** is the unit tangent to the branch (Keller, 1977; Kuznetsov, 2004). Folds were located where *dd/ds* changed sign. A fold of cycles (saddle-node of cycles) is confirmed when a Floquet multiplier passes through +1 there.

We validated the procedures against known results, and independently checked the Hopf points with the Routh–Hurwitz criterion: *c*_1_*c*_2_−*c*_3_ = 0 for the three-variable chain and 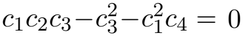 for the four-species model, where *c*_*k*_ are the coefficients of the characteristic polynomial. This gave *d* = 0.0600 and −0.1227, identical to the eigenvalue estimates. The three Hopf points (*K*_*H*_ = 7*/*3 for the Rosenzweig–MacArthur model at *d* = 1, *d* = 0.06005 for the food chain and *d* = −0.12275 for the four-species model) were reproduced independently in Maple 17 (script `Verificacao_Hopf_Maple17.mpl`, supplementary material). We also reproduced the Lyapunov exponent of the Vano system at *d* = 0 (0.0200; published value 0.0203).

### 5.3 Static test: decomposition of leaf-litter mixtures

The simplest test of Eq. (1) does not involve dynamics: does the deformed sum describe the combined effect of species in a mixture? We used the litter-bag experiment of Njoroge et al. (2026), with data and code archived by Dossa and Njoroge (2026; Zenodo, doi:10.5281/zenodo.20195726). Litter from six tree and six liana species was incubated singly, in six two-species mixtures and in nine four-species mixtures. Bags with three mesh sizes (0.07, 2 and 5 mm, controlling access by soil fauna) were placed in three blocks and harvested after 30, 60, 220 and 365 days. For each valid mixture bag we computed the contribution of component *i* as *x*_*i*_ = *w*_*i*_ ↕_*i*_, where *w*_*i*_ is its initial mass fraction in the bag and ↕_*i*_ is the mean fractional mass loss of the same species incubated alone in the same block, mesh size and harvest. This gave 486 mixtures with complete monoculture references (187 two-species and 299 four-species).

We compared five models for the observed fractional mass loss of a mixture: additive (∑_*i*_ *x*_*i*_); constant offset (∑_*i*_ *x*_*i*_ + *c*, a conventional mixture effect); deformed with one *d* (*x*_1_ ⊕_*d*_ · · · ⊕_*d*_ *x*_*n*_, Eq. 3); and offset and deformed models with one parameter per mesh size. Parameters were estimated by least squares and models were compared by AIC. Uncertainty in *d* was obtained by a cluster bootstrap that resampled whole mixture compositions (300 replicates). As an out-of-sample test, models were fitted to two-species mixtures only and used to predict the four-species mixtures.

### 5.4 Fitting functional responses to data

In typical functional-response experiments, one predator is offered *N*_0_ prey for a time *t*_*f*_, and eaten prey are not replaced. The prey density therefore declines during the trial, and the expected number eaten must be obtained by integrating

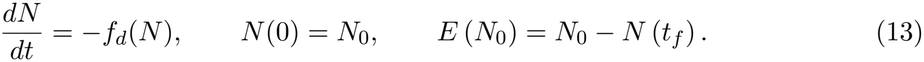

For *d* = 1 this is equivalent to Rogers’ random-predator equation (Rogers, 1972). The observed number eaten in each trial was modelled as binomial with *N*_0_ trials and probability *E* (*N*_0_) */N*_0_.

We estimated *a, h* and *d* by maximum likelihood (Nelder–Mead, several starting values) and compared:

- the full model;
- three special cases: type I (*d* = −1), Ivlev (*d* = 0) and Holling II (*d* = 1), using AIC and likelihood-ratio tests (1 d.f.);
- a generalised type III response, *f* = *aN* ^1+*q*^*/* (1 + *ahN* ^1+*q*^) (Real, 1977), as an external benchmark with the same number of parameters. (The exponent *q* is unrelated to the entropic index *q*_*T*_ of Section 2.3.)

Profile-likelihood 95% confidence intervals for *d* were computed over −1.5 ≤ *d* ≤ 12.

We used the two datasets distributed with the R package frair (Pritchard et al., 2017):

- the amphipods *Gammarus duebeni celticus* and *G. pulex* feeding on *Simulium* larvae for 40 h (Paterson et al., 2015), with 112 trials per species;
- *Bythotrephes* feeding on small, medium and large prey for 12 h (D. Barrios-O’Neill), with 24 trials per size class.

### 5.5 Competition data

We used the original time series of Gause (1934a, 1934b) as digitised and distributed in the R package gauseR (Mühlbauer et al., 2020). We analysed four experiments in which *P. aurelia* (species 1) and *P. caudatum* (species 2) were grown alone and together: (A) Gause (1934a), Figs. 2–3, in standardised volume units; (B) Gause (1934b), Appendix Table 3, in numbers of individuals; and (C, D) Gause (1934b), Figs. 24 and 25, in standardised volume units. Experiment A appears twice in the package, digitised independently from the journal article and from the book (Fig. 22). The two digitisations agree within 1–2%, and we used the former. Experiments A and B used Gause’s standard medium: Osterhout’s salt solution, unbuffered, to which one standardised platinum loop of fresh *Bacillus pyocyaneus* was added daily as food, with the medium changed daily (Gause, 1934b, Chapter V). Experiments C and D were run in Osterhout’s medium buffered with KH_2_PO_4_, with low (“half-loop”) and high (“one-loop”) concentrations of bacteria, respectively (Gause, 1934b, Chapter V; Figs. 24–25; see also the gauseR documentation). Because they differed only in the amount of food, C and D are a direct contrast in food supply. Appendix Table 3 of Gause (1934b) gives the numbers of individuals in the same series of cultures whose volumes are plotted in Fig. 22 of the book and in Figs. 2–3 of Gause (1934a); experiments A and B are therefore the same cultures expressed in two units (volume and individuals), and their carrying capacities and competition coefficients agree after conversion with Gause’s volume factor of 0.39 for *P. aurelia* (Table 6).

**Fig. 2.**
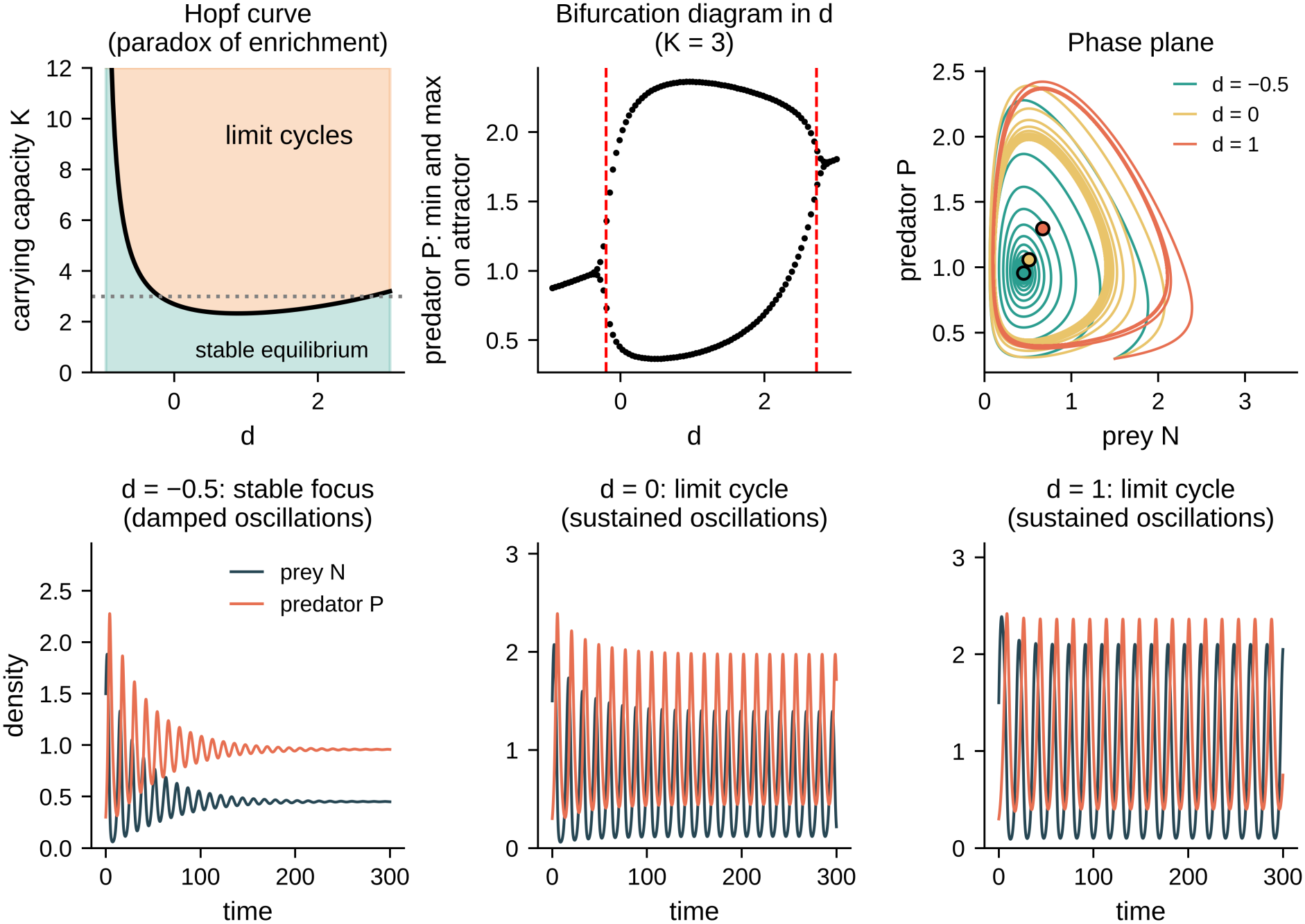
Deformed Rosenzweig–MacArthur model, Eq. (11). Top left: Hopf curve *K*_*H*_ (*d*). Top centre: minimum and maximum predator density on the attractor at *K* = 3 (red: Hopf points). Top right: phase plane for *d* = −0.5, 0, 1. Bottom: time series, showing a stable focus (*d* = −0.5) and limit cycles (*d* = 0, 1).

**Fig. 3.**
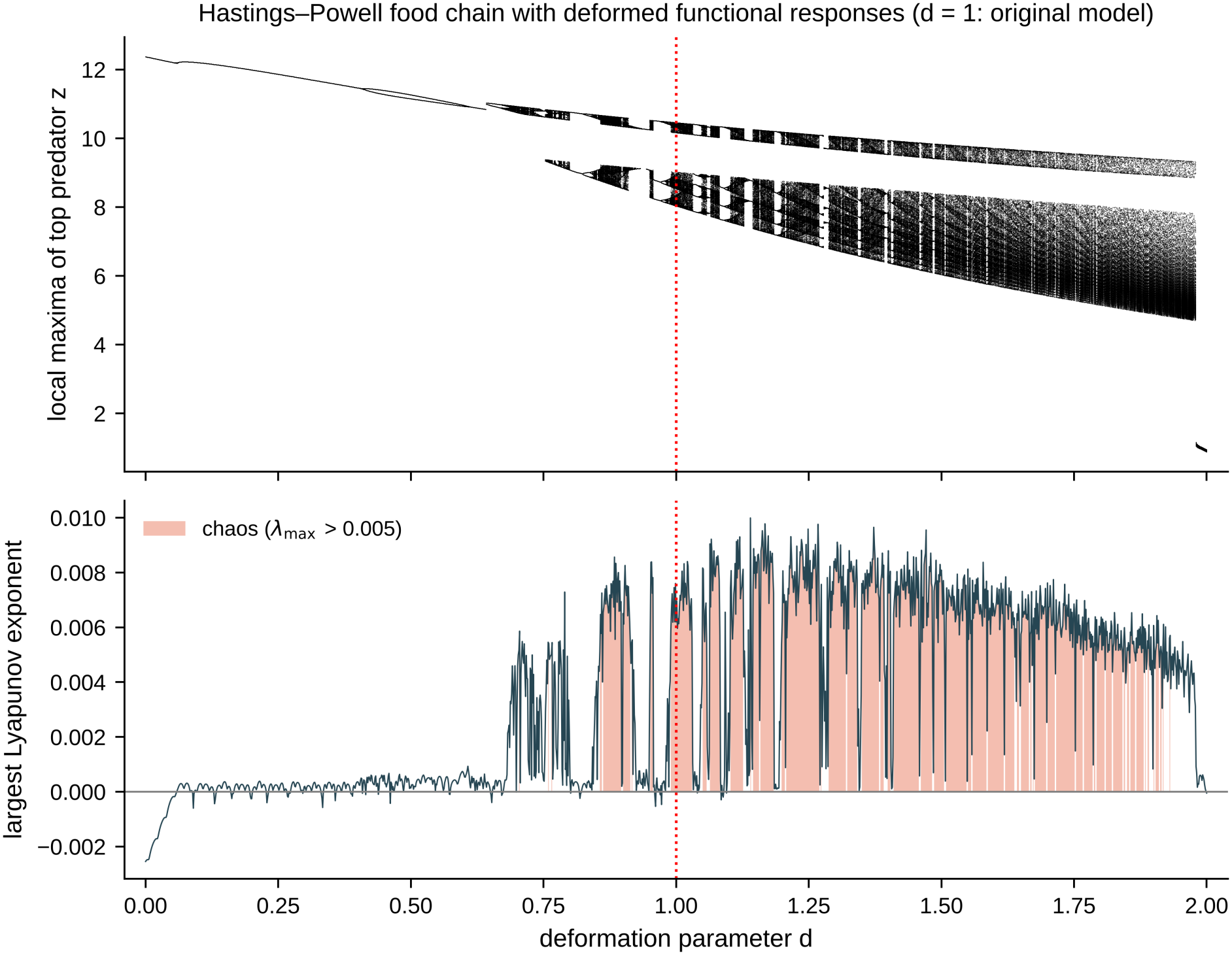
Hastings–Powell food chain with deformed responses, Eq. (12). Top: local maxima of the top predator *z* after transients. Bottom: largest Lyapunov exponent; shading marks *λ*_max_ *>* 0.005, a more conservative threshold than the value of 0.002 used to classify chaos in the text (Section 5.1). Dotted line: original model (*d* = 1).

### 5.6 Fitting and comparing competition models

We compared the deformed model, Eq. (8), with two alternatives: classical LV (*d* = 0), and the Gilpin–Ayala *θ*-logistic competition model (Gilpin and Ayala, 1973),

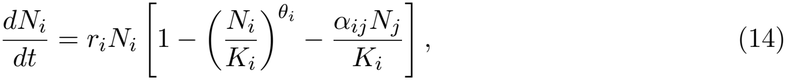

which adds two curvature parameters instead of one interaction parameter.

For each experiment, the two monocultures and the mixture were fitted jointly. All models shared the same *r*_*i*_, *K*_*i*_ and *α*_*ij*_ across treatments, and the initial densities of the three cultures were estimated as free parameters. We assumed Gaussian errors on the log(1 + *N*) scale with a common variance within each experiment. The ordinary differential equations were integrated with LSODA (SciPy), and parameters were estimated by minimising the residual sum of squares with Nelder–Mead followed by Powell’s method, from several starting values. Models were compared by AIC and, for the nested hypothesis *d* = 0, by likelihood-ratio tests. Confidence intervals for *d* were obtained from profile likelihoods, re-optimising all other parameters at each fixed value of *d*.

### 5.7 Time series and phase-plane analysis

To see how the fitted models generate the observed dynamics, we analysed each experiment in the phase plane (*N*_1_, *N*_2_). For each experiment we plotted (i) the vector field (*dN*_1_*/dt, dN*_2_*/dt*) of the fitted deformed model as streamlines, (ii) the zero-growth isoclines of both species under the classical and deformed fits (Appendix A.3), (iii) the fitted trajectories of the mixed culture, integrated from the estimated initial densities, and (iv) the observed mixed-culture densities, paired by sampling day. The long-term outcome predicted by each fit was classified from the invasion growth rates of the two species at the boundary equilibria (Appendix A.3).

To isolate the effect of the deformation on the dynamics, we then fixed all other parameters at their estimates for experiment D and varied *d* between −0.9 and 5. For each value we recorded the transient peak of *P. caudatum*, the position of the attracting equilibrium, its Jacobian eigenvalues *λ*_1_, *λ*_2_ and the return time *T*_*R*_ (Box 1). Complex eigenvalues would indicate an oscillatory (spiral) approach, and real ones a monotonic approach.

### 5.8 Heterogeneity of d among experiments

To test whether *d* is a property of the species pair or varies among experimental conditions, we computed profile likelihoods for *d* in every experiment on a common grid (−1 ≤ *d* ≤ 3.5, step 0.25). Because experiments are independent and all other parameters are experiment-specific, the profile log-likelihood of a common *d* is the sum of the experiment-specific profiles. Likelihood-ratio tests compared (i) a common *d* against *d* = 0 (1 d.f.), (ii) experiment-specific *d* against a common *d* (3 d.f.), and (iii) experiment-specific *d* against *d* = 0 (4 d.f.). As a complementary random-effects analysis, we combined the experiment-specific estimates, with standard errors from the curvature of each profile, in a DerSimonian–Laird meta-analysis, and report the between-experiment standard deviation *τ* and *I*^2^. Experiment-level tests of *d* = 0 are reported with a Bonferroni correction for four comparisons.

### 5.9 Software

All analyses were carried out in Python 3 (NumPy, SciPy, pandas, Matplotlib) with the package `ecologia_deformada`, which has four modules:

- `algebra` implements Eqs. (1)–(6);
- `modelos` implements Eqs. (7)–(12);
- `ajuste` implements the fitting procedures of Sections 5.4 and 5.6;
- `dinamica` implements integration, equilibrium classification, Lyapunov exponents and continuation.

Scripts, processed data, graphical interfaces and a description of every analysis are archived on Zenodo (Mundim and Mundim, 2026; https://doi.org/10.5281/zenodo.25011668), and key results were checked independently (Section 5.2). A short usage guide is given in Appendix D.

## 6 Results

The first three subsections examine how *d* changes model dynamics (theory); the remaining subsections confront the framework with data, from a static combination rule (Section 6.4) through feeding (Section 6.5) to the dynamics of competing populations (Sections 6.6–6.8).

### 6.1 Predator–prey: d moves the Hopf bifurcation

The critical carrying capacity of the deformed Rosenzweig–MacArthur model, Eq. (11), depended strongly on *d* (Table 3; Fig. 2).

**Table 3.**
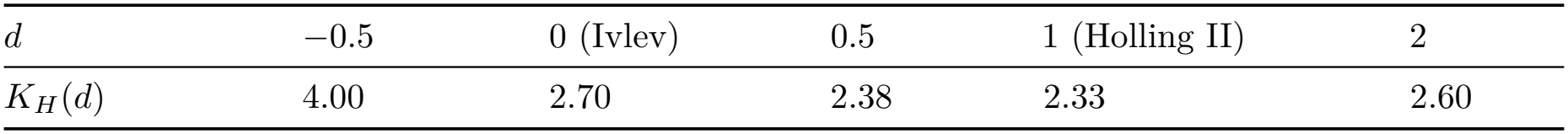
Critical carrying capacity *K*_*H*_ (*d*) at the Hopf bifurcation of Eq. (11) (*r* = *a* = *h* = *e* = 1, *m* = 0.4). were checked independently (Section 5.2). A short usage guide is given in Appendix D.

As *d* → −1, *K*_*H*_ → ∞: with a type I response the equilibrium is stable at any enrichment. At *K* = 3, the equilibrium was a stable focus (damped oscillations) for *d <* −0.20 and *d >* 2.72, and a limit cycle existed between these two Hopf points. Whether enrichment destabilises a predator–prey system therefore depends on the shape of the response, now summarised by one number.

### 6.2 Food chain: from equilibrium to chaos

Continuation and simulation of Eq. (12) gave a consistent sequence as *d* increased (Figs. 3 and 4):

**Fig. 4.**
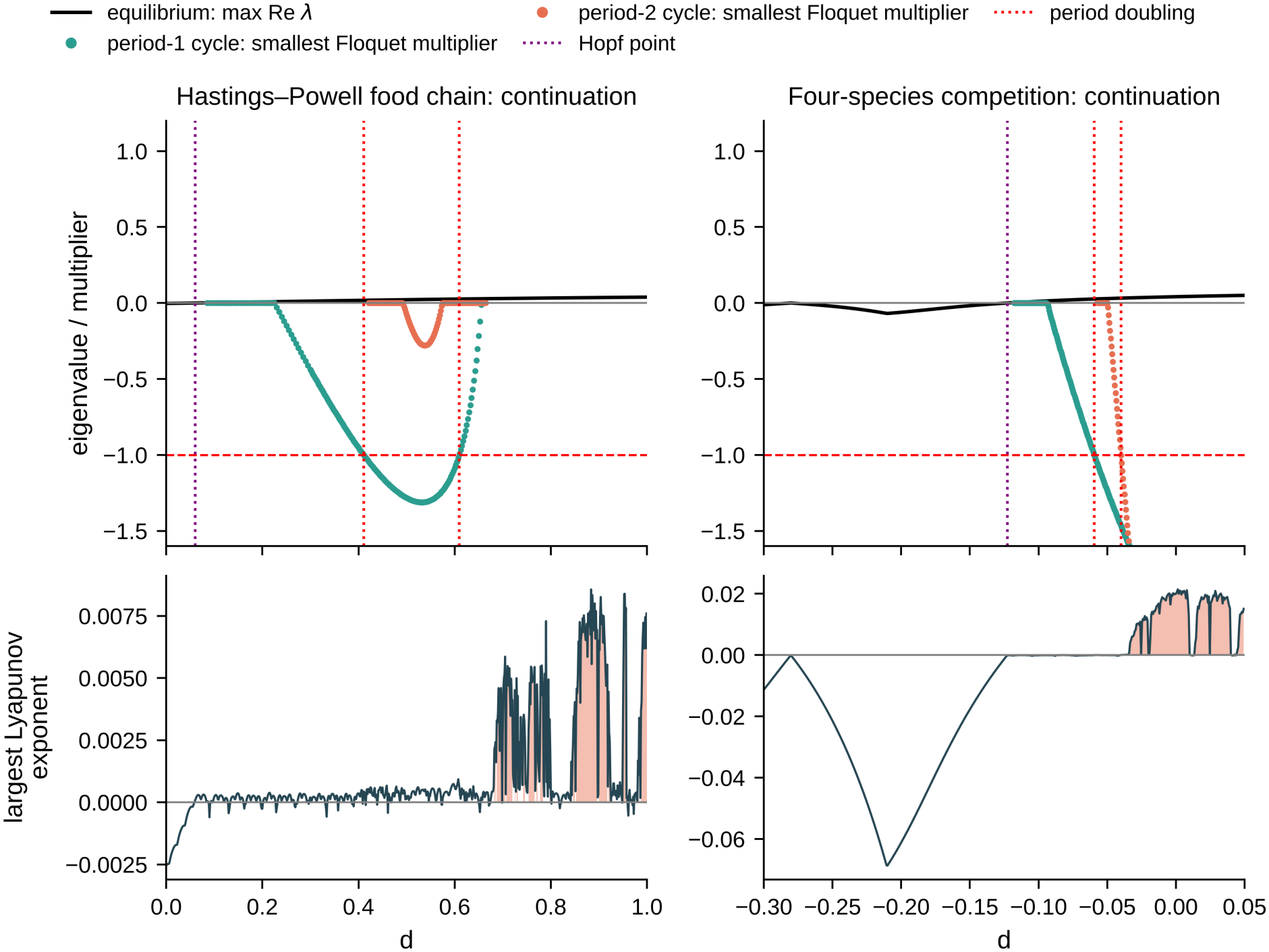
Numerical continuation. Top: largest real part of the equilibrium eigenvalues (black) and smallest Floquet multiplier of the period-1 (green) and period-2 (orange) cycles. Purple: Hopf points; red: period doublings, where a multiplier crosses −1 (dashed line). Bottom: largest Lyapunov exponent over the same range. Left: food chain, Eq. (12); right: four-species competition, Eq. (9).

1. *d <* 0.060: stable equilibrium, with all eigenvalues having negative real parts.
2. *d* = 0.060: Hopf bifurcation. The initial period of the cycle is 2*π/ω* = 57.7 time units.
3. 0.06 *< d <* 0.41: stable period-1 cycle. Its smallest Floquet multiplier decreased from near 1 to −1.
4. *d* = 0.411: period doubling.
5. 0.41 *< d <* 0.61: stable period-2 cycle, with two slightly different maxima of the top predator, for example 11.15 and 11.26 at *d* = 0.5.
6. *d* = 0.609: reverse period doubling. The period-1 cycle regained stability, forming a “period-doubling bubble”.
7. *d* = 0.6646: saddle-node (fold) bifurcation of cycles. Pseudo-arclength continuation shows that the stable period-1 cycle collides with an unstable cycle of the same period and both disappear. At the fold the largest non-trivial Floquet multiplier passes through +1, while the period increases from 74 to 79 time units (Fig. 5). Beyond the fold the branch continues as an unstable cycle and snakes back and forth in *d*, with further folds at *d* = 0.584, 0.950, 0.805, 1.145 and 0.963. Short stretches of stability appear near some folds. The period grows steadily along the branch, from 79 to more than 140. This snaking, with increasing period, is the signature expected when a branch of cycles approaches a homoclinic orbit of Shilnikov type, a known organising centre of chaos in food-chain models (Kuznetsov and Rinaldi, 1996). We did not, however, compute the homoclinic orbit itself.
8. *d* ≳ 0.69: after the stable cycle has disappeared at the fold, the attractor becomes chaotic, with positive Lyapunov exponents over 82% of the range 0.69 ≤ *d* ≤ 1.98, interspersed with periodic windows.

**Fig. 5.**
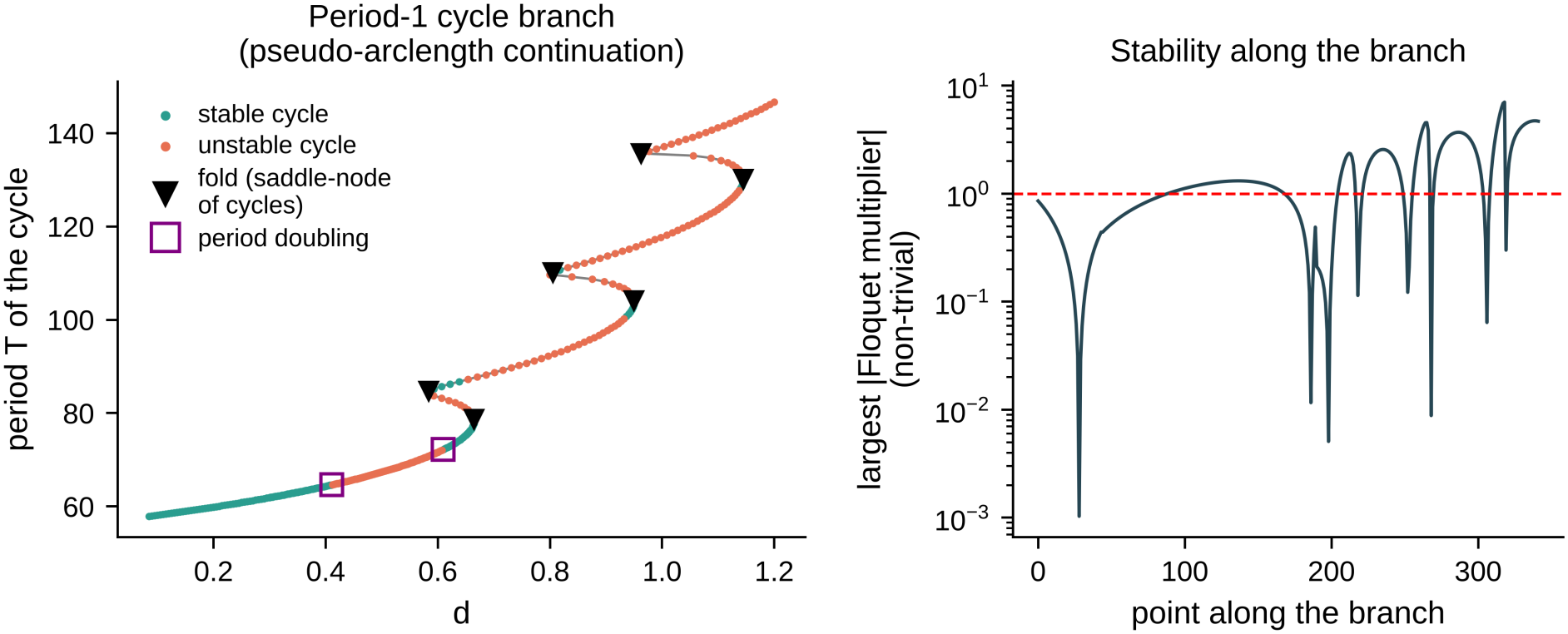
Period-1 cycle branch of the food chain obtained by pseudo-arclength continuation. Left: period *T* as a function of *d*; green, stable cycles; orange, unstable cycles; triangles, folds (saddle-node bifurcations of cycles); squares, period doublings. Right: largest modulus of the non-trivial Floquet multipliers along the branch (red line: 1).

The original model (*d* = 1) lies in this chaotic band, and the chaotic attractor was lost near *d* = 2.

### 6.3 Four competing species: sub-additivity removes chaos

Following the interior equilibrium of Eq. (9) from *d* = 0 towards negative values gave the following sequence (Figs. 4 and 6):

**Fig. 6.**
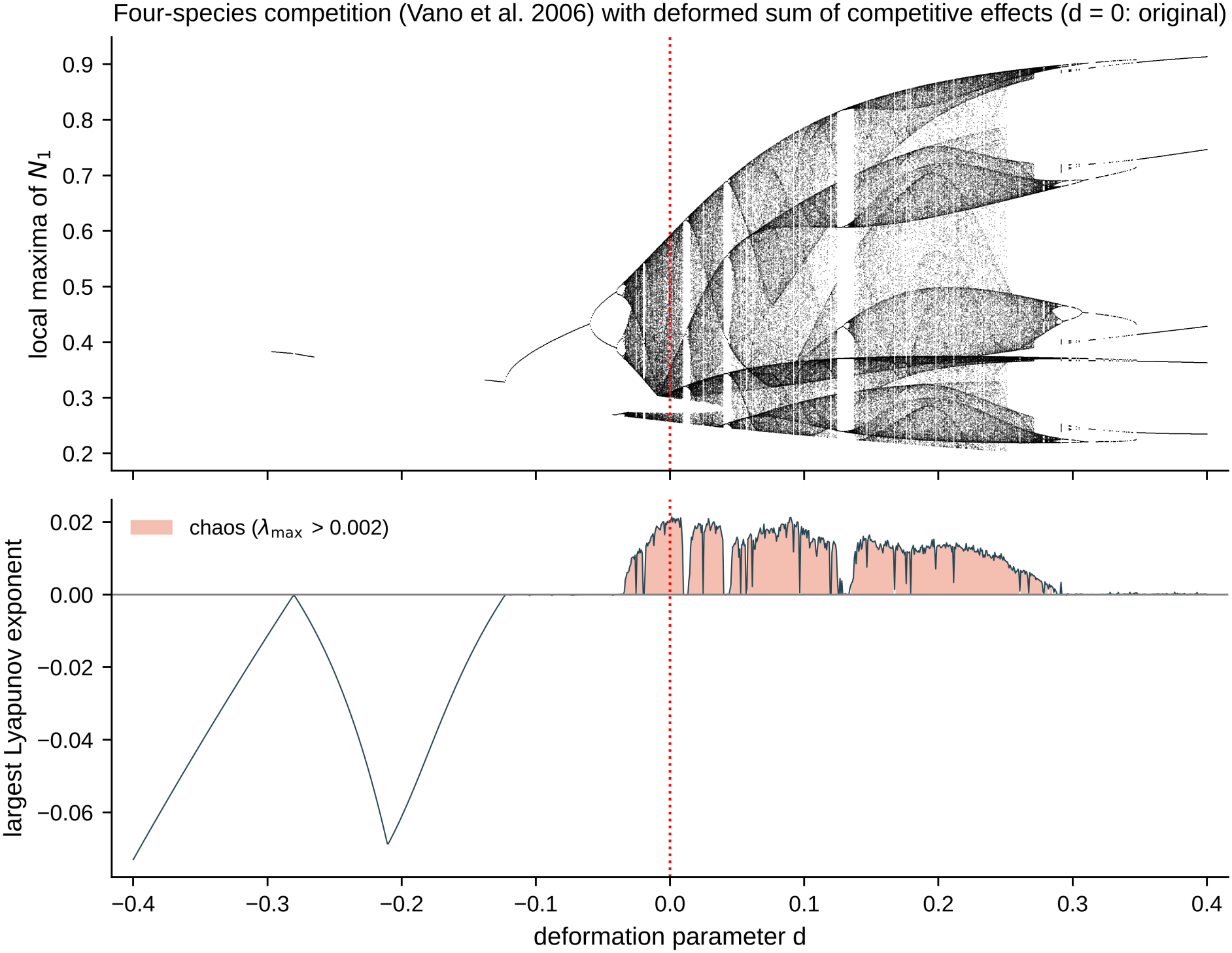
Four-species competition with a deformed sum of competitive effects, Eq. (9). Top: local maxima of *N*_1_ after transients. Bottom: largest Lyapunov exponent; shading marks chaos. Dotted line: original model (*d* = 0).

1. *d <* −0.123: the interior equilibrium is stable. Near *d* = −0.28 it collides with the boundary equilibrium in which species 3 is absent, and for more negative *d* species 3 is excluded.
2. *d* = −0.1227: Hopf bifurcation, with initial period 33.4.
3. −0.123 *< d <* −0.059: stable period-1 cycle.
4. *d* = −0.0595: period doubling.
5. *d* = −0.0400: second period doubling.

If the doublings follow Feigenbaum scaling, they accumulate at *d*_*∞*_ ≈ *d*_2_ + (*d*_2_ − *d*_1_) */*(*δ* − 1) = −0.0400 + 0.0195*/*3.67 ≈ −0.035. This agrees with the onset of positive Lyapunov exponents at *d* ≈ −0.033. Chaos then persisted, with narrow periodic windows, up to *d* ≈ 0.28 (91% of grid points chaotic), beyond which the system returned to periodic oscillations.

Read from right to left, a small degree of sub-additivity (*d* ≈ −0.04, that is, a 4% reduction of the product terms) is enough to undo the cascade and replace chaos by regular cycles.

### 6.4 Litter mixtures: a constant mixture effect

Across 486 mixtures, observed mass loss exceeded the additive expectation by 2.8 percentage points on average (SD 15.4). A model with a constant offset (*c* = 0.028) was clearly preferred over the additive model (Δ*AIC* = 13.3) and over the deformed sum (Δ*AIC* = 12.1; Table 4). The deformed sum estimated a small negative deformation (*d* = −0.22; 95% bootstrap CI −0.50 to 0.02), and mesh-specific deformations were all compatible with zero (Fig. 7). When models were fitted to two-species mixtures and used to predict four-species mixtures, no model improved appreciably on additivity (RMSE 0.149–0.159). Departures from additivity in this system were therefore real but approximately constant, rather than proportional to the product of the component contributions as the deformed sum predicts.

**Table 4.** Models for the fractional mass loss of litter mixtures (*n* = 486). Mesh sizes 0.07, 2 and 5 mm. ΔAIC is relative to the best model.

| Model | Parameters | ΔAIC | RMSE, 4-species mixtures (fitted on 2-species) |
|---|---|---|---|
| Additive | – | 13.3 | 0.152 |
| Constant offset | *c* = 0.028 | 0.0 | 0.149 |
| Deformed sum | *d* = −0.22 | 12.1 | 0.153 |
| Deformed, per mesh | *d* = −0.00, −0.25, −0.36 | 14.6 | 0.159 |
| Offset, per mesh | *c* = 0.014, 0.030, 0.038 | 2.0 | 0.155 |

**Fig. 7.**
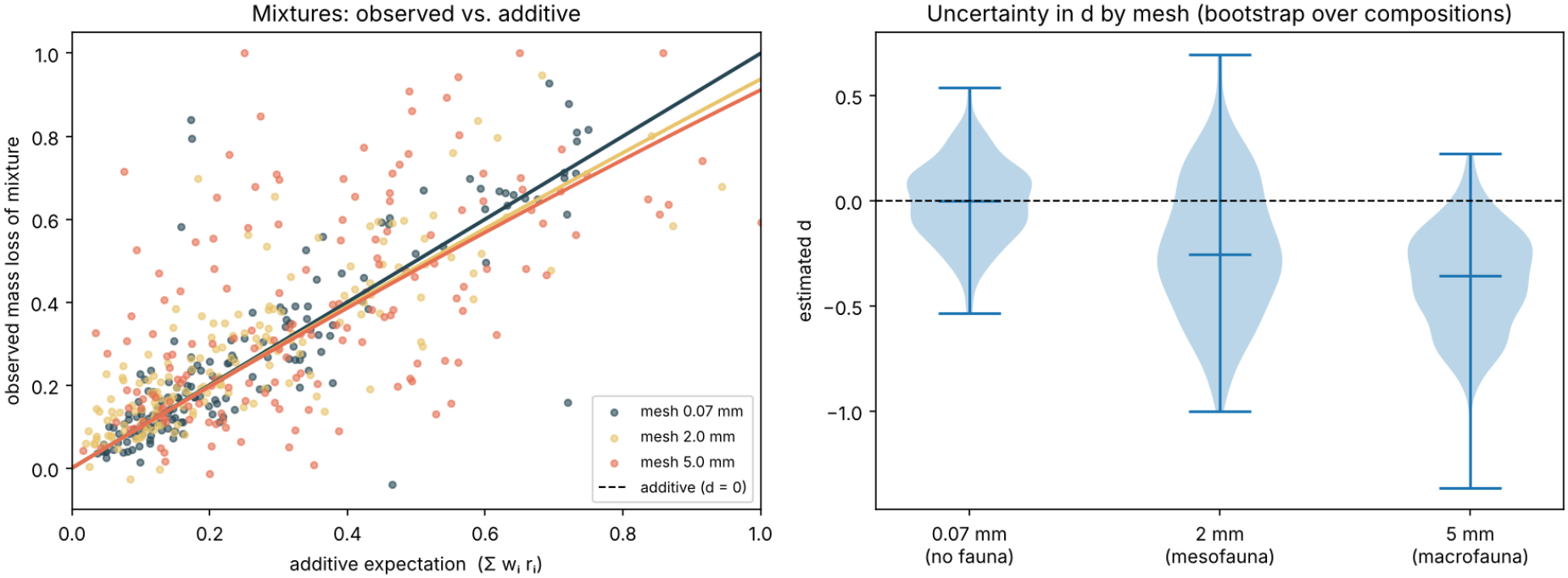
Leaf-litter mixtures. Left: observed versus additive-expected mass loss, with the deformed sums fitted per mesh size. Right: bootstrap distributions of the mesh-specific deformation parameter *d*.

### 6.5 Functional responses in experimental data

The deformed family was informative in the two amphipod datasets and showed its limits in the *Bythotrephes* data (Fig. 8; Table 5):

**Table 5.** Fits of the deformed functional response to five experiments. AIC values are relative to the best model in each row. CI: 95% profile-likelihood interval; “∞” marks an interval unbounded above within the explored range.

| Experiment | *n* | *d* (95% CI) | ΔAIC deformed | ΔAIC type I | ΔAIC Ivlev | ΔAIC Holling II | ΔAIC type III (gen.) |
|---|---|---|---|---|---|---|---|
| *G. d. celticus* | 112 | 0.18 (−0.28 to 7.5) | 1.8 | 5.3 | 0.0 | 0.7 | 2.4 |
| *G. pulex* | 112 | → ∞ (1.6 to ∞) | 0.9 | 31.6 | 9.2 | 3.7 | 0.0 |
| *Bythotrephes*, small | 24 | at bound | 5.6 | 5.5 | 6.7 | 6.7 | 0.0 |
| *Bythotrephes*, medium | 24 | at bound | 9.9 | 11.4 | 11.8 | 11.8 | 0.0 |
| *Bythotrephes*, large | 24 | −1.13 (−1.5 to ∞) | 2.0 | 0.0 | 0.6 | 1.4 | 1.1 |

**Fig. 8.**
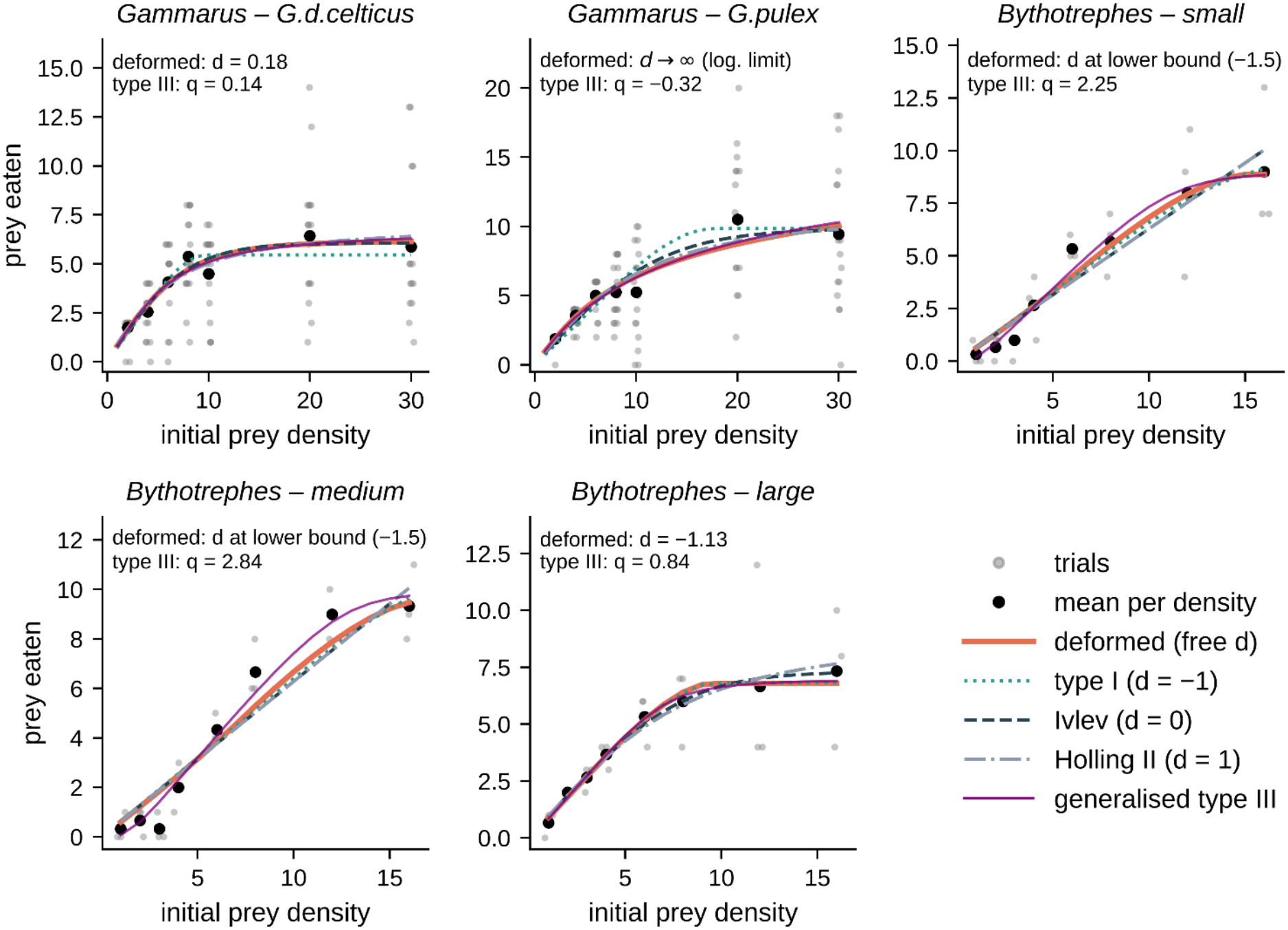
Functional-response experiments (grey points: trials; black points: means) with fitted curves: deformed family (orange), its special cases and a generalised type III model (purple). The curves give expected prey eaten during the trial, accounting for prey depletion, Eq. (13).

- ***G. d. celticus*:** the estimate was *d* = 0.18 (95% CI −0.28 to 7.5). The type I response was rejected (*p* = 0.020), but Ivlev (*p* = 0.69) and Holling II (*p* = 0.35) were not. With one parameter fewer, Ivlev had the lowest AIC.
- ***G. pulex*:** both classical saturating forms were rejected (Ivlev *p* = 0.001; Holling II *p* = 0.028; type I *p <* 10^−7^). The likelihood increased steadily with *d*, the lower confidence limit was 1.6 and the upper limit was unbounded: the data favoured the logarithmic limit, in which intake keeps increasing slowly with prey density without a clear plateau. The generalised type III model gave a similar fit (Δ*AIC* = 0.9) with an exponent below zero (*q* = −0.32), which also describes a sub-hyperbolic, slowly saturating response.
- ***Bythotrephes*, small and medium prey:** the responses were sigmoid (type III). The deformed family cannot produce the zero initial slope of a type III response. The estimate of *d* was pushed to the lower bound of the search (−1.5), where the family bends upwards as much as it can (Section 2.5), and the generalised type III model was clearly better (Δ*AIC* = 5.6 and 9.9; *q* = 2.3 and 2.8).
- ***Bythotrephes*, large prey:** all saturating forms fitted similarly, and *d* was not identifiable (the interval spans the whole explored range).

### 6.6 Gause’s competition experiments

All three competition models reproduced the overall outcome of Gause’s experiments: *P. aurelia* increased to a plateau while *P. caudatum* peaked and then declined in mixture (Fig. 9). The deformed model improved on classical LV in experiments C (*d* = −0.72, 95% profile CI −0.97 to −0.47; Δ*AIC* = −5.4; *p* = 0.006) and D (*d* = 2.46, CI 1.21 to 4.46; Δ*AIC* = −18.8; *p <* 0.001). Both remained significant after Bonferroni correction for four tests (Table 6). In these two experiments the deformed model also had a lower AIC than the *θ*-logistic model, which uses two extra parameters instead of one. In the longer experiments A and B, *d* was positive but not distinguishable from zero (*d* = 0.62 and 0.42; *p* = 0.21 in both), and the *θ*-logistic model was marginally preferred in B (Δ*AIC* = −2.7). No model captured the early peak of *P. caudatum* in experiments A and B.

**Table 6.**
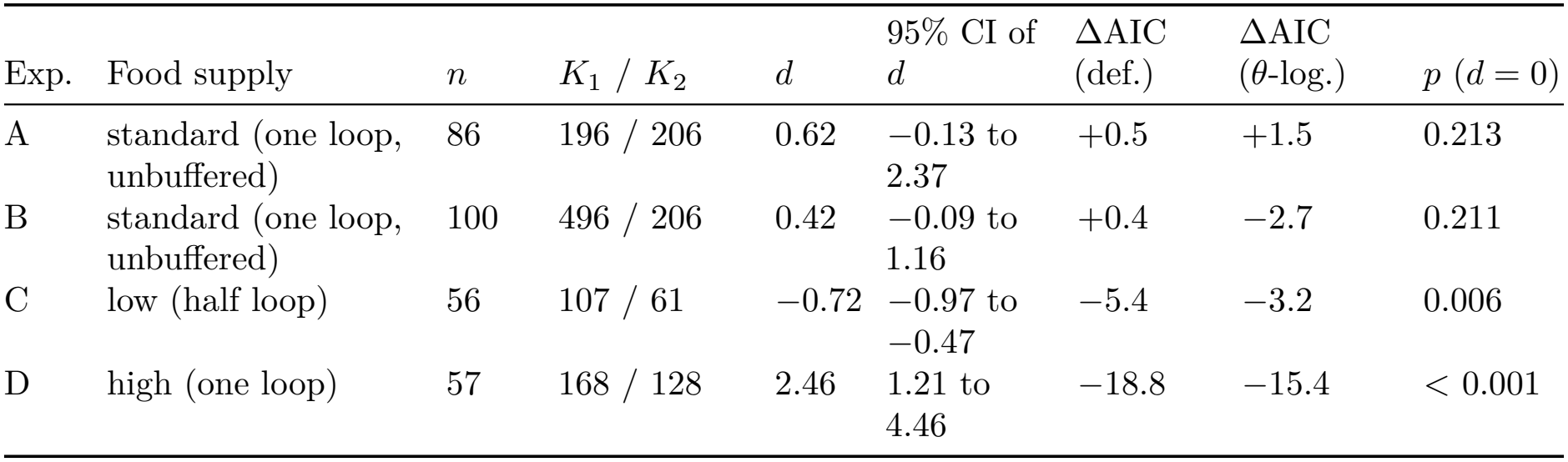
Fits to Gause’s *P. aurelia* (1) – *P. caudatum* (2) experiments. Food supply refers to the concentration of bacteria; *K* values are from the classical LV fit. ΔAIC relative to classical LV; negative values favour the alternative model. A: Gause (1934a), Figs. 2–3; B: Gause (1934b), Appendix Table 3 (individuals); C, D: Gause (1934b), Figs. 24–25 (standardised volume).

| Exp. | Food supply | *n* | *K*<sub>1</sub> / *K*<sub>2</sub> | *d* | 95% CI of *d* | ΔAIC (def.) | ΔAIC (*θ*-log.) | *p* (*d* = 0) |
|---|---|---|---|---|---|---|---|---|
| A | standard (one loop, unbuffered) | 86 | 196 / 206 | 0.62 | −0.13 to 2.37 | +0.5 | +1.5 | 0.213 |
| B | standard (one loop, unbuffered) | 100 | 496 / 206 | 0.42 | −0.09 to 1.16 | +0.4 | −2.7 | 0.211 |
| C | low (half loop) | 56 | 107 / 61 | −0.72 | −0.97 to −0.47 | −5.4 | −3.2 | 0.006 |
| D | high (one loop) | 57 | 168 / 128 | 2.46 | 1.21 to 4.46 | −18.8 | −15.4 | < 0.001 |

**Fig. 9.**
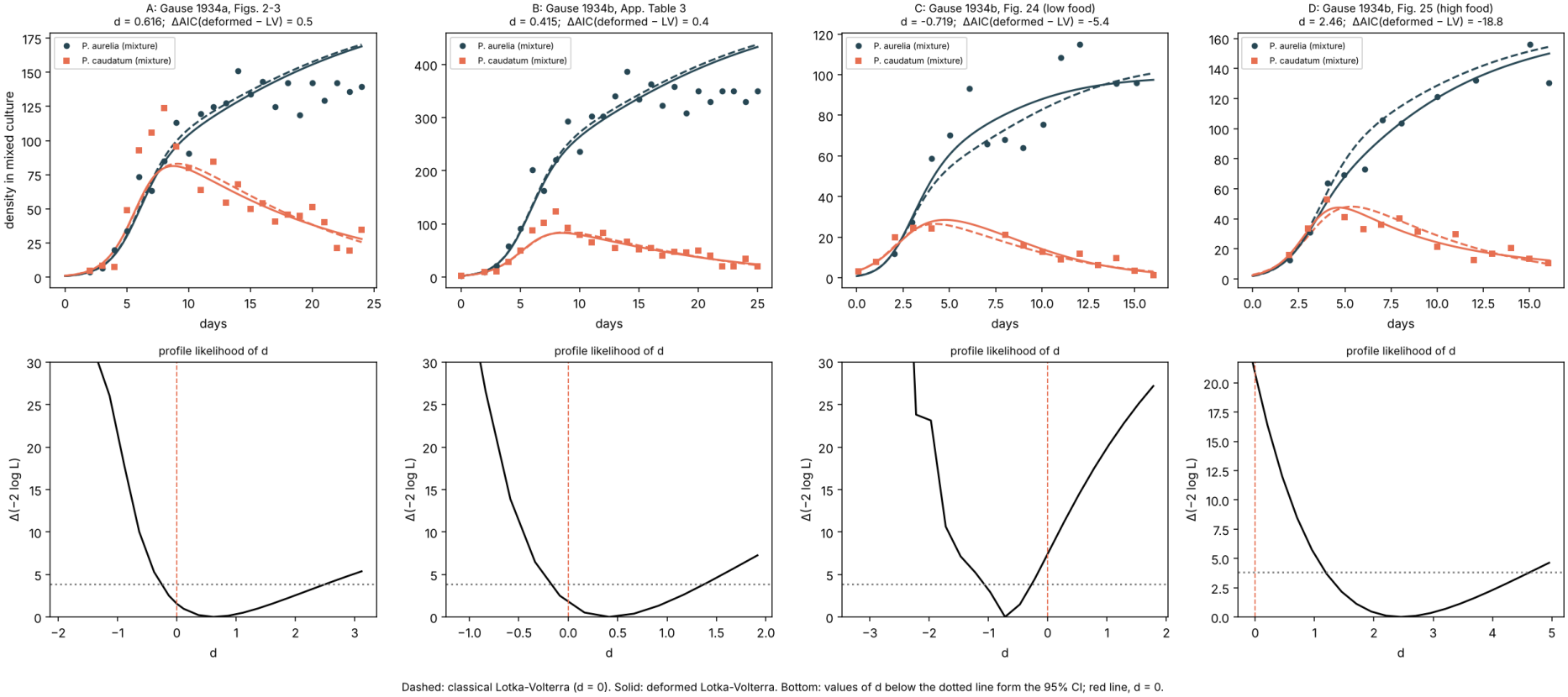
Mixed cultures in Gause’s experiments (points) with classical (dashed) and deformed (solid) Lotka–Volterra fits (top), and profile likelihoods of *d* (bottom). Values below the dotted line form the 95% CI; the red line marks *d* = 0.

### 6.7 Heterogeneity of d and the role of food supply

Pooling the profile likelihoods, the four experiments jointly rejected additivity (experiment-specific *d* versus *d* = 0: LR = 31.3, 4 d.f., *p <* 0.001). A common deformation was positive (*d* = 0.57, 95% CI 0.10 to 1.21; LR = 5.9, *p* = 0.015), but experiment-specific values differed far more than expected by chance (LR = 25.4, 3 d.f., *p <* 0.001; random-effects *I*^2^ = 88%, *τ* = 1.29; Fig. 10). The largest contrast was between experiments C and D, which differed only in the concentration of bacteria in the buffered medium (Gause, 1934b). Carrying capacities were higher with more food for both species (*P. aurelia* 107 versus 168; *P. caudatum* 61 versus 128 volume units), and the sign of *d* reversed: competition was sub-additive at low food and strongly super-additive at high food.

**Fig. 10.**
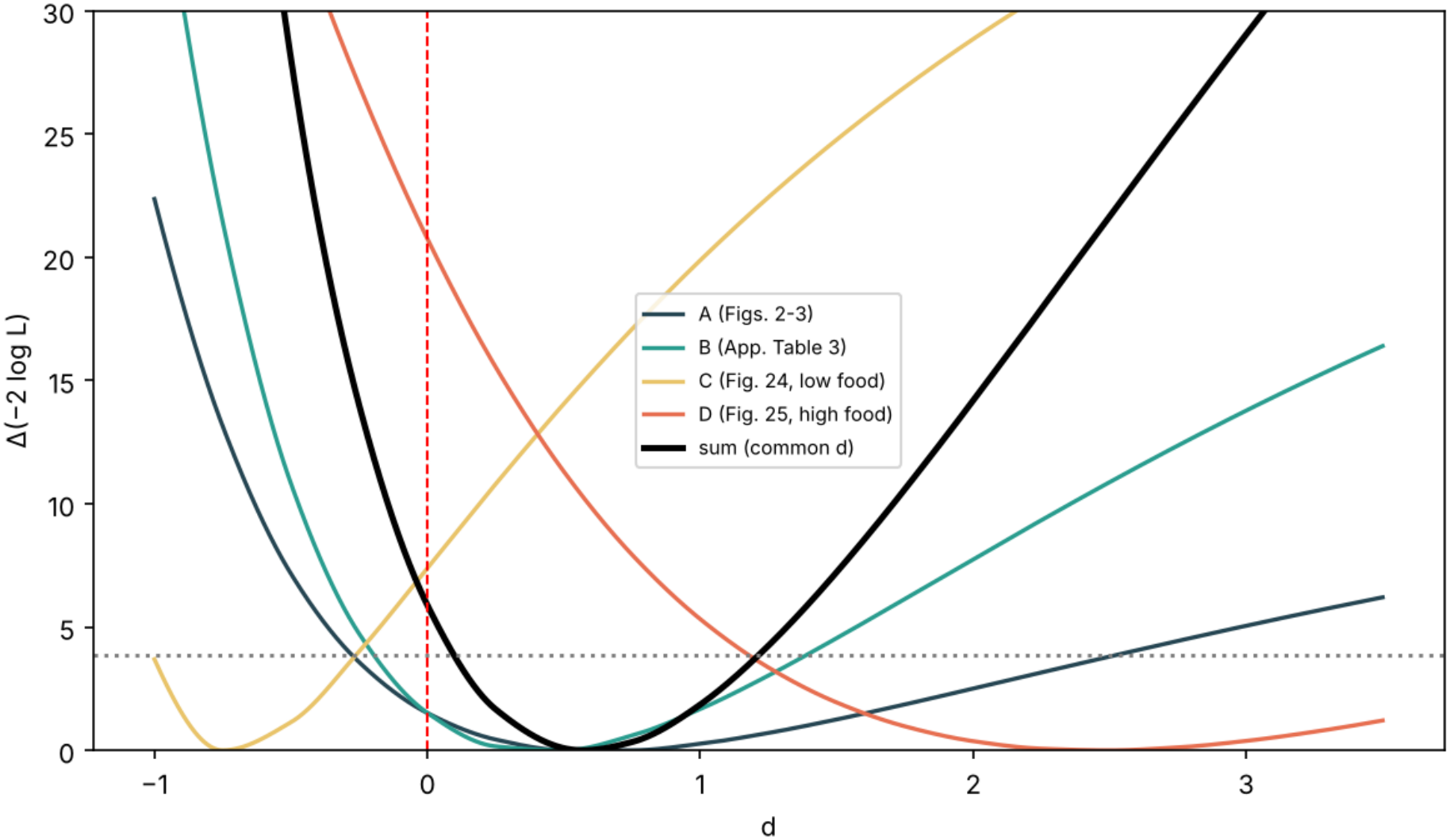
Profile likelihoods of *d* for each experiment (colours) and their sum (black), which is the profile of a common *d*. Dotted line: 95% threshold; red dashed line: *d* = 0.

### 6.8 Phase planes and transient dynamics

The phase planes show the same sequence in all four experiments (Fig. 11). Starting from low densities, both species first increase together, because neither is yet limited. The trajectory then bends as it approaches the isocline of *P. caudatum*, crosses it, and *P. caudatum* declines while *P. aurelia* continues to increase towards its carrying capacity. The hump-shaped path in the phase plane is the time-series pattern of Fig. 9 seen from a different angle: the peak of *P. caudatum* occurs where the trajectory crosses its isocline.

**Fig. 11.**
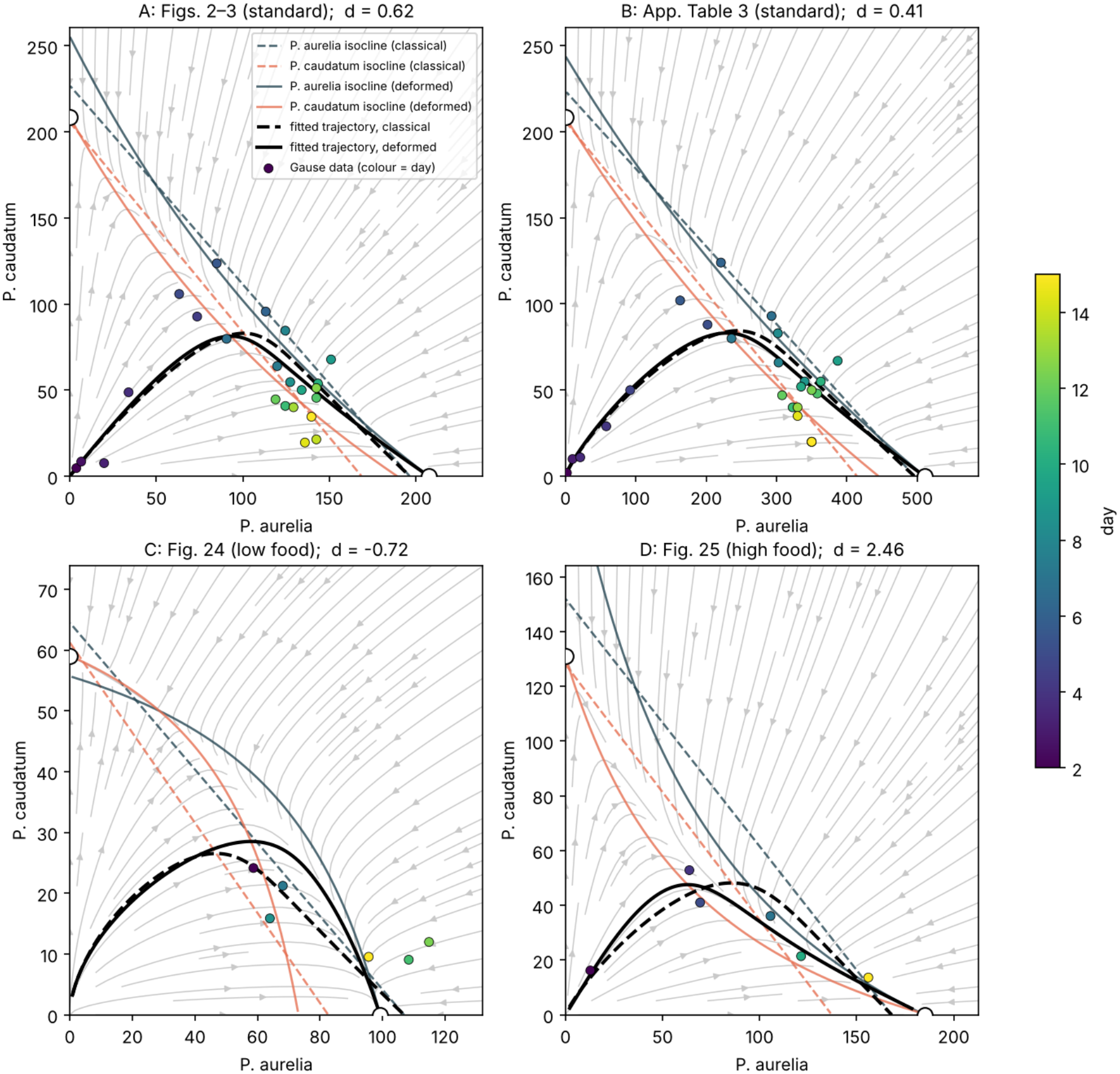
Phase planes of the four mixed-culture experiments. Grey streamlines: vector field of the fitted deformed model. Lines: isoclines of P. aurelia (dark) and P. caudatum (orange) under the classical (dashed) and deformed (solid) fits. Black lines: fitted trajectories (dashed, classical; solid, deformed). Points: observed densities coloured by day. Open circles: boundary equilibria (*K*_1_, 0) and (0, *K*_2_) of the deformed fit.

The deformation bends the isoclines into hyperbolae (Fig. 11; Appendix A.3). With *d >* 0 (experiments A, B and D) the isoclines curve towards the origin, so the mixture reaches the zone of negative growth for *P. caudatum* at lower combined density. With *d <* 0 (experiment C) they bulge outwards. The classical and deformed trajectories are similar early on and diverge mainly in the second half of each experiment, where the data showed the largest misfit of the classical model.

The predicted long-term outcome was not equally constrained in all experiments. In A and B, both fits predict exclusion of *P. caudatum* (invasion growth rate of *P. caudatum* at (*K*_1_, 0): −0.08 and −0.10 d^−1^ for the deformed fit). In C, the deformed fit places both invasion rates slightly below zero (−0.34 and −0.10 d^−1^), which corresponds to bistability, whereas the classical fit predicts exclusion of *P. caudatum*. In D, the deformed fit gives a near-zero invasion rate for *P. caudatum* (+0.009 d^−1^), with a coexistence equilibrium at less than 1% of its carrying capacity. Because *d* does not enter the invasion criteria (Section 4.1), these differences arise from the jointly re-estimated *K*_*i*_ and *α*_*ij*_, not from *d* itself. They show that series of 15–25 days determine the transient well but the final outcome only weakly.

Varying *d* with all other parameters fixed changed the transient strongly and the eigen-structure of the equilibrium only slightly (Fig. 12). Across −0.9 ≤ *d* ≤ 5, the transient peak of *P. caudatum* fell from 95 to 40 volume units and occurred earlier (day 6.9 at *d* = −0.75 versus day 4.4 at *d* = 4). The equilibrium density of *P. caudatum* fell from 21 to below 1 unit, while *P. aurelia* stayed close to 183. Both eigenvalues were real and negative for every *d* (for example −1.03 and −0.0086 d^−1^ at *d* = 2.46), so the approach to equilibrium was monotonic, without oscillations, as required by Section 4.1. The slow eigenvalue gave a return time of 106–116 days, much longer than any of Gause’s experiments: in the final days of each experiment the cultures were still slowly drifting towards their equilibrium.

**Fig. 12.**
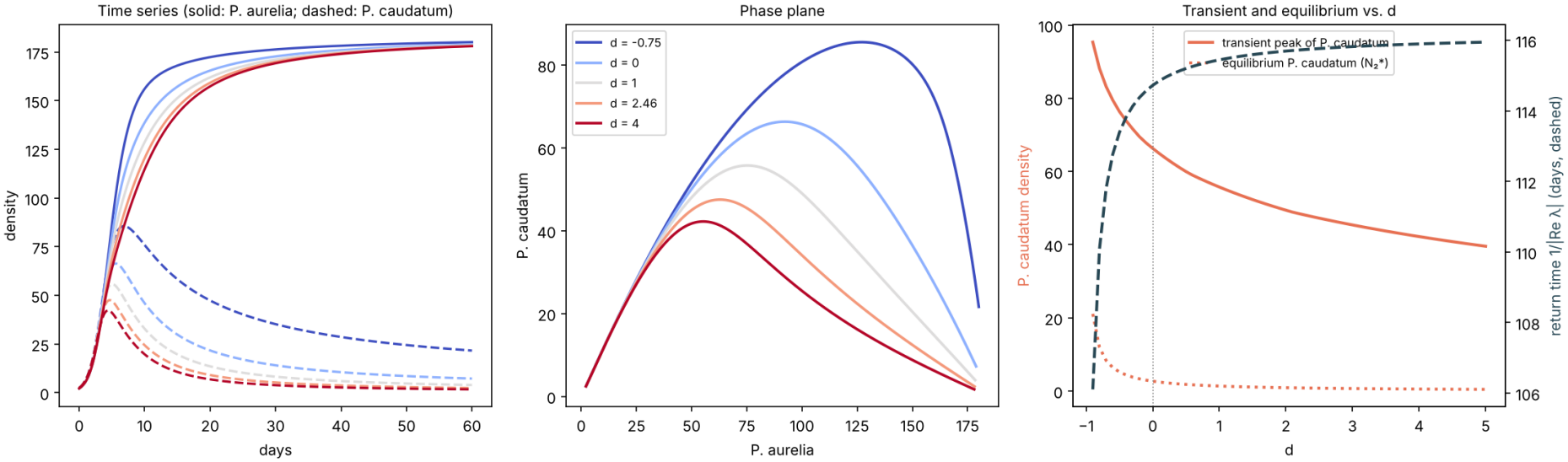
Effect of the deformation parameter on the dynamics, with all other parameters fixed at the estimates for experiment D. Left: time series of P. aurelia (solid) and P. caudatum (dashed). Centre: the same trajectories in the phase plane. Right: transient peak and equilibrium density of P. caudatum (orange) and the return time *T*_*R*_ of the attracting equilibrium (dashed) as functions of *d*.

## 7 Discussion

### 7.1 One rule, three tools, one meaning

The deformed sum is a minimal change to arithmetic, one product term with one coefficient, yet it organises several parts of population ecology:

- **In competition**, it measures how intra- and interspecific pressures combine, and in Gause’s experiments it captured departures from additivity that the classical model missed, with fewer parameters than the *θ*-logistic alternative (Section 6.6).
- **In survival**, it gives the function for which combined pressures multiply survival probabilities. For *d >* 0 this function is May’s aggregation model, with *d* equal to the squared coefficient of variation of risk.
- **In feeding**, it gives a family of functional responses ordered by the sharpness of saturation, which contains the classical forms as special points.

In all three cases, *d* has the same meaning: the departure of combined effects from additivity. Because the components are scaled by carrying capacity or by a maximum rate, *d* is dimensionless and comparable across experiments and systems.

### 7.2 What is new and what is not

The deformed algebra does not replace classical theory, and its usefulness does not rest on claims that “usual theories do not apply”. The models are ordinary differential equations, analysed here with standard tools. Several building blocks are known:

- the escape function (May, 1978);
- the classical responses (Holling, 1959; Ivlev, 1961);
- product-form higher-order interactions (Bairey et al., 2016).

Interpolating between functional responses is not new either. Gaine and Banerjee (2025) studied pattern formation in a predator–prey model whose response is a weighted average of the Ivlev and Holling II forms, with the weight as a parameter. The family *f*_*d*_ differs in three respects: it is derived from the deformed algebra rather than constructed as a mixture; for *d >* 0 it has a mechanistic interpretation (gamma-distributed risk); and it extends beyond the two classical forms, to the type I response at *d* = −1 and the logarithmic limit as *d* → ∞. We found no earlier use of this family as a continuous link between the classical responses, although a search of the literature can never be exhaustive. The contribution is to unify these elements under one parameter and to make the structural sensitivity of ecological models measurable. Fussmann and Blasius (2005) showed that functional responses that fit data almost equally well can predict very different responses to enrichment, and Gaine et al. (2023) showed the same for chaos in the Hastings–Powell model, comparing alternative functional responses one at a time. In our framework, these discrete alternatives become points on a continuous axis. The question “Ivlev or Holling?” becomes “what is *d*, and how close is it to a bifurcation?”, a question that can be answered with data and confidence intervals.

### 7.3 Non-additivity changes abundance, not invasibility

Because the deformation term vanishes when either species is rare, invasion growth rates and therefore the classical conditions for mutual invasibility are unaffected (Section 4.1; Fig. A3). Non-additivity of this form changes how much each species achieves when both are abundant. It shifts equilibrium densities, the shape of isoclines, the local stability condition (Appendix A.4) and the transient approach to equilibrium, but not whether a rare species can invade. This separates the effect of non-additivity on abundance from its effect on coexistence, a distinction that is often blurred in discussions of higher-order interactions (Levine et al., 2017; Letten and Stouffer, 2019). With more than two species the situation changes: the deformed sum of Eq. (9) couples the pairwise terms, and *d* can move the community across bifurcations (Section 6.3), even excluding a species (species 3 for *d <* −0.28).

### 7.4 From transients to chaos: how d acts on dynamics

The theoretical and empirical results together show that the effect of *d* on dynamics depends on the number and type of interacting variables, as Box 1 anticipates.

In two-species competition both off-diagonal Jacobian elements are negative, so the eigenvalues at any equilibrium are real (Appendix A.5). The approach to equilibrium is therefore monotonic, possibly after a single hump such as the peak of *P. caudatum*, but never a damped oscillation, and chaos is excluded by the Poincaré–Bendixson theorem. Within these limits, *d* acts mainly on the transient. In Gause’s system, a larger *d* lowered and advanced the peak of the inferior competitor and accelerated its decline, while leaving the slow approach to equilibrium almost unchanged (Fig. 12). Because return times exceeded the duration of every experiment, Gause’s cultures were observed almost entirely in the transient phase. This is where most of the information about *d* resides, and it supports the growing view that transient dynamics, not only equilibria, deserve attention in ecology (Hastings et al., 2018).

When interactions have opposite signs, as between a predator and its prey, the equilibrium can be a focus and *d* can change the qualitative dynamics. Placed in the prey equation, Eq. (10), the deformation only modulates damped oscillations; placed in the functional response, Eq. (11), it moved the enrichment threshold for cycles by a factor close to two (Table 3). With three or more variables, the sign and size of *d* affected the qualitative dynamics, not only abundances. In the food chain, *d* took the system from equilibrium through cycles and a period-doubling bubble to chaos. In four-species competition, sub-additive combination of competitive effects removed chaos through a reversed period-doubling cascade, in agreement with the view that higher-order interactions can stabilise competitive communities (Grilli et al., 2017).

### 7.5 What the data say

The three empirical tests probe the deformed sum at increasing levels of organisation, and they illustrate both its value and its limits.

#### Static mixtures

The litter experiment shows that non-additivity does not always take the product form assumed by the deformed sum. Mixtures decomposed slightly faster than expected, a common observation (Gartner and Cardon, 2004). However, the excess was roughly constant rather than proportional to the product of component contributions, and no combination rule improved predictions for four-species mixtures. Part of the reason may be the response variable. Fractional mass loss is bounded and integrates decomposition over time, whereas the deformation may act on the underlying rate. A test on decomposition constants is a natural next step. More generally, the product form gives the deformed sum a falsifiable signature, and the litter results show that this signature can be rejected by data.

#### Feeding

For *G. pulex*, both classical saturating forms were rejected, and the data pointed to a response that saturates more slowly than Holling II. This information would be lost if only the two classical models were compared. For *G. d. celticus* the estimate was compatible with both Ivlev and Holling II, which shows that the family does not force departures from the classical forms where the data do not support them. For two of the *Bythotrephes* experiments the response was sigmoid. Such type III responses, caused by learning, prey switching or refuges, accelerate at low density, and no member of the family can describe them. A natural extension would combine the deformation with an exponent on prey density, as in the generalised type III model, at the cost of one more parameter.

#### Competition and context dependence

The strongest empirical result is that *d* is not a fixed attribute of the species pair. The same two *Paramecium* species competed sub-additively when bacteria were scarce and super-additively when bacteria were abundant. One interpretation consistent with this pattern is that, at low food, intra- and interspecific demands draw on a shared, already depleted supply, so their combined impact saturates and is less than the sum (the sub-additive reading of Table 1). At high food, dense mixed cultures may generate additional costs that both species produce together, such as interference or the accumulation of metabolic products, and that grow with the product of the two densities (the super-additive reading). These mechanisms are hypotheses that the present data cannot separate, but they lead to a clear prediction: *d* should change monotonically along a gradient of resource supply. This finding places the deformed model within the broader literature on context-dependent species interactions (Chamberlain et al., 2014). Rather than adding mechanism-specific terms for each context, the deformation parameter offers a common currency. Experiments, environments or species pairs can be compared by their estimated *d*, and the drivers of variation in *d* can then be analysed directly.

Combined with the theoretical results, the switch from sub-additive competition at low food to super-additive competition at high food suggests a hypothesis for experiments: enrichment may favour complex dynamics not only by raising carrying capacities, as in the paradox of enrichment, but also by rendering interactions more super-additive. In the food chain (Section 6.2) larger *d* led towards chaos, and in the four-species community (Section 6.3) sub-additivity suppressed it.

### 7.6 Limitations

- **Example parameter sets**. The dynamical results are for particular parameter sets and should not be generalised without further exploration.
- **Continuation**. Our continuation used single shooting with natural-parameter and pseudo-arclength steps. It identified the fold of cycles that ends the stable period-1 regime of the food chain (*d* = 0.6646), but we did not compute the homoclinic orbit suggested by the snaking branch, nor the third and higher period doublings in the competition model. Collocation-based packages (AUTO-07p, MatCont) would allow these finer structures to be resolved.
- **Functional-response data**. The functional-response data come from five experiments. Fitting to large databases such as FoRAGE (Uiterwaal et al., 2022) would show how often *d* departs from the classical values. The binomial likelihood assumes that trials at the same prey density vary only by chance; overdispersion among predators would make the confidence intervals too narrow, and a beta-binomial likelihood would be a natural check. In addition, *a, h* and *d* are correlated in the fits, so *d* is best interpreted together with the fitted curve rather than alone.
- **Competition data**. Our competition analyses rely on digitised mean time series from four experiments, without replicate-level data, so measurement error and among-replicate variation are not separated. Residuals of successive observations in a time series are also likely to be positively autocorrelated, which our independent-error likelihood ignores. The *p*-values and confidence intervals for *d* should therefore be read as approximate and probably somewhat optimistic; the main conclusion, the change of sign of *d* between experiments C and D, rests on intervals that do not overlap. The profile for experiment C reaches the lower edge of the admissible domain (*d* ≥ −1, Appendix A.3), so its lower bound is approximate. The contrast between low and high food rests on a single pair of experiments. Experiments A and B are the same cultures in two units (Section 5.5), so they are not independent; the heterogeneity tests of Section 6.7, which treat the four series as independent, overstate the information they contain, although the contrast between C and D does not depend on them.
- **Model structure**. The LV family, deformed or not, lacks explicit resource dynamics and time delays and therefore misses the early peak of *P. caudatum*. The deformed and *θ*-logistic models describe related departures from the classical model and could not be fully discriminated in all experiments. The long-term outcome of competition (exclusion, bistability or marginal coexistence) was weakly constrained by series of 15–25 days, so outcome classifications in Section 6.8 should be read as properties of the fitted models rather than as firm predictions.
- **Interpretation of** *d*. The heterogeneity interpretation holds only for *d >* 0. For *d <* 0, the deformation is phenomenological.

### 7.7 Outlook

Four extensions follow directly. First, experiments that cross several resource levels with replicated mono- and mixed cultures would test whether *d* varies monotonically with resource supply. Second, deriving the deformed model from explicit consumer–resource dynamics would give *d* a mechanistic meaning in terms of resource depletion and interference. Third, multispecies experiments would test the prediction of Eq. (9) that all higher-order terms are fixed by the pairwise coefficients and a single *d*. Fourth, fitting the deformed functional response to large compilations of feeding experiments, and to experiments with prey or predator heterogeneity measured independently, would test the interpretation of *d >* 0 as *CV* ^2^ of risk.

## 8 Conclusions

A single algebraic rule, the deformed sum *x* ⊕_*d*_ *y* = *x* + *y* + *d xy*, generates three tools that are usually built separately: non-additive competition, a survival function linked to heterogeneity of risk, and a continuous family of functional responses. In all of them one parameter, *d*, has the same meaning: how much combined effects exceed (*d >* 0) or fall short of (*d <* 0) their sum.

Setting *d* = 0 recovers the classical models exactly: Lotka–Volterra competition, exponential survival and the Ivlev response. Holling type II and the capped type I response are recovered at *d* = 1 and *d* = −1. The approach therefore does not replace established theory but contains it. Classical models become points on a continuous axis, and additivity becomes a hypothesis that can be tested rather than an assumption.

This brings four practical advantages:

1. **One parameter, one interpretation**. Non-additivity in competition, predation and survival is measured on the same dimensionless scale and can be compared across systems and conditions. For *d >* 0 it has a mechanistic reading, as the squared coefficient of variation of risk among individuals.
2. **Testable with standard data**. *d* is estimated with confidence intervals from ordinary experiments. Likelihood-ratio tests then decide whether the classical model (*d* = 0, or *d* = 1 for Holling II) is adequate or whether the data require a departure from it.
3. **Structural sensitivity made measurable**. The question “which functional form?” becomes “what is *d*, and how close is it to a bifurcation?”.
4. **Reusable tools**. The derivations are given step by step, and the documented software and interfaces make the method available without specialised programming.

The parameter *d* matters for dynamics, not only for abundances. In two-species competition it preserves invasion criteria but changes isoclines, abundances and transients. With two species in a predator–prey interaction it moved the Hopf bifurcation that underlies the paradox of enrichment by a factor close to two. With three or more species it created, preserved or suppressed chaos through recognisable bifurcation sequences: Hopf, period doubling, a fold of cycles and a period-doubling cascade. In data, the deformed functional response separated cases compatible with the classical forms from a case that rejected both, and it showed its limits where responses were sigmoid; in leaf-litter mixtures, the product form was rejected. Applied to Gause’s experiments, the deformed competition model showed that competition between *Paramecium* species departs from additivity and that the direction of this departure depends on food supply. Non-additivity is thus a measurable, context-dependent property of interactions, and *d* is the parameter that measures it. It shapes both how many individuals coexist and how their populations fluctuate.

## Data availability

Code, data and graphical interfaces supporting this study are openly available on Zenodo at https://doi.org/10.5281/zenodo.25011668 (Mundim and Mundim, 2026). The functional-response data are those distributed with the R package frair (Pritchard et al., 2017), including the amphipod data of Paterson et al. (2015). The Gause time series are those distributed with gauseR (Mühlbauer et al., 2020), and the litter data are those of Dossa and Njoroge (2026).

## Declaration of generative AI and AI-assisted technologies in the writing process

During the preparation of this work the authors used Claude (Anthropic; Claude Opus models accessed through claude.ai, 2026) and DeepSeek (2026) [LLM] in order to:

- critically assess earlier versions of the manuscript and propose the form of the deformed Lotka–Volterra model tested here, which the authors then adopted;
- locate and prepare the published data sets (Gause’s time series from the gauseR package, the leaf-litter data of Dossa and Njoroge, 2026, and the functional-response data of the frair package);
- write and document the Python code for simulation, continuation, model fitting, profile likelihoods, heterogeneity analysis, phase-plane analysis and figures, and run these analyses under the authors’ direction;
- draft and revise the English text of the manuscript, including the appendices, from the authors’ instructions, notes and earlier drafts;
- search the literature and check bibliographic details of the references.

The research question, the original idea of applying the deformed algebra to population dynamics, the choice of the experiments to be analysed, and the decisions on the scope and interpretation of the work are the authors’. The Hopf bifurcation points were verified independently by the authors in Maple 17 (supplementary script `Verificacao_Hopf_Maple17.mpl`). After using these tools, the authors reviewed and edited the content as needed, checked the derivations, code and results, and take full responsibility for the content of the published article. The AI tools are not authors.

## Appendix A. Mathematical properties of the deformed sum and of the deformed Lotka–Volterra model

### A.1 Algebraic properties

For *x, y, z* in the domain D_*d*_ = {*x* : 1 + *d x >* 0}, the deformed sum (Eq. 1) satisfies

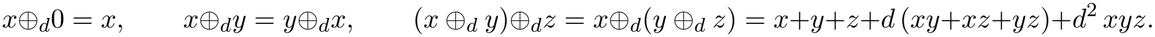

All these properties follow from the factorisation of Eq. (2), which generalises to Eq. (3) for *n* terms and, after taking logarithms, gives the isomorphism with ordinary addition, Eq. (4), with lim_*d→*0_ *φ*_*d*_(*x*) = *x*. Every element has a deformed inverse, and the deformed difference is

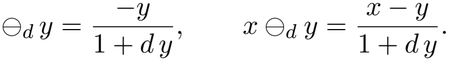

The deviation from additivity, *x* ⊕_*d*_ *y* − (*x* + *y*) = *d xy*, is the quantity estimated from data. With *d* = 1 − *q*_*T*_, Eq. (1) is the *q*-sum of non-extensive statistics (Tsallis, 1988; Nivanen et al., 2003; Borges, 2004). For probabilities, *d* = −1 gives Bliss independence, *x* + *y* − *xy* = 1 −(1 − *x*)(1 − *y*), so *d*≠ −1 measures dependence between the two contributions (Matsuzoe and Wada, 2015).

### A.2 Geometry of the deformed sum

Consider *F* (*x, y*; *d*) = *x* ⊕_*d*_ *y* as a surface over the (*x, y*) plane (Fig. A1). Its gradient and Hessian are

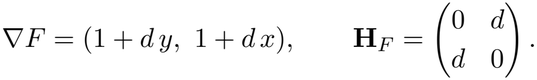

For *d* = 0 the surface is the plane *F* = *x* + *y*. For *d*≠ 0 the only critical point is

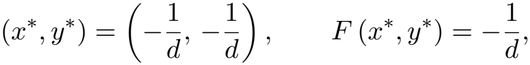

and because det **H**_*F*_ = −*d*^2^ *<* 0 it is a saddle. The level curves *F* = *c* are the hyperbolae (1 + *d x*)(1 + *d y*) = 1 + *d c*, whose asymptotes *x* = −1*/d* and *y* = −1*/d* pass through the saddle. The saddle lies exactly on the boundary of the domain *D*_*d*_: inside the domain, *F* increases monotonically in both arguments, and this is the region used in the ecological applications. When the contributions are positive, *d >* 0 bends the surface upward (super-additivity) and *d <* 0 bends it downward (sub-additivity), and the bending grows with the product *xy*.

**Fig. A1.**
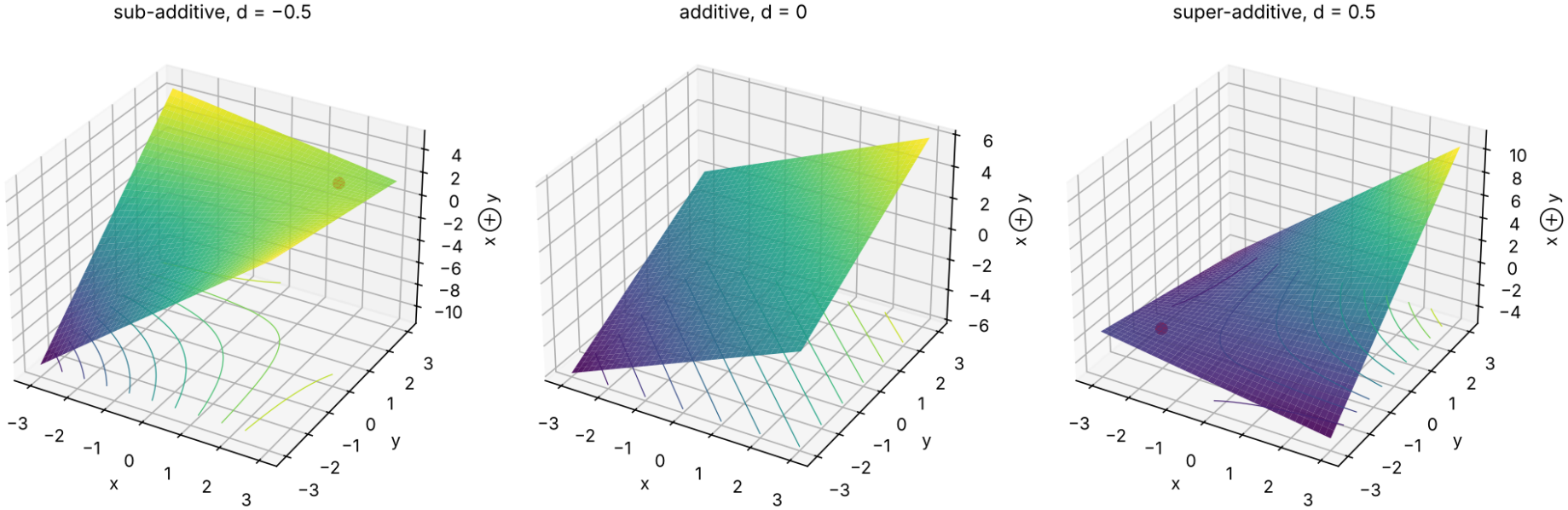
The surface *F* (*x, y*) = *x* ⊕_*d*_ *y* for *d* = −0.5, 0 and 0.5. The red point marks the saddle at *x* = *y* = −1*/d*, which lies on the boundary of the admissible domain 1 + *d x >* 0.

The rate of change of *F* along any trajectory (*x*(*t*), *y*(*t*)) follows from the chain rule:

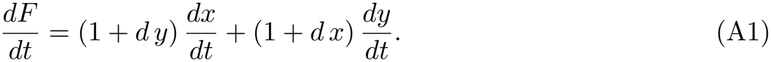

Equation (A1) is an identity. It holds for any dynamics of *x* and *y*, so it describes how the combined quantity responds to the two components but cannot, by itself, determine their dynamics. Substituting any pair of growth laws into (A1) returns those same laws for every value of *d*. For this reason the deformation is placed inside the per-capita growth rates (Eq. 8), where it changes the dynamics. Equation (A1) remains useful as a diagnostic: with *x* = *u*_*i*_ and *y* = *x*_*ij*_ it gives the rate of change of the total competitive pressure on species *i*.

### A.3 Isoclines, equilibria and invasion

Setting the bracket of Eq. (8) for species 1 to zero gives its non-trivial isocline,

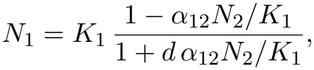

a hyperbola that reduces to the classical straight line when *d* = 0; the isocline of species 2 is analogous (Fig. A2). The boundary equilibria are (*K*_1_, 0) and (0, *K*_2_), as in classical LV. At (*K*_1_, 0) the per-capita growth rate of a rare invader of species 2 (its invasion growth rate) is

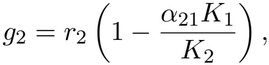

because the deformation term *d u*_2_*x*_21_ is proportional to *N*_2_ and vanishes as *N*_2_ → 0; *g*_1_ at (0, *K*_2_) is analogous. The invasion criteria, and hence the parameter regions of coexistence, exclusion and bistability, are therefore the same as in the classical model (Fig. A3). Interior equilibria solve

**Fig. A2.**
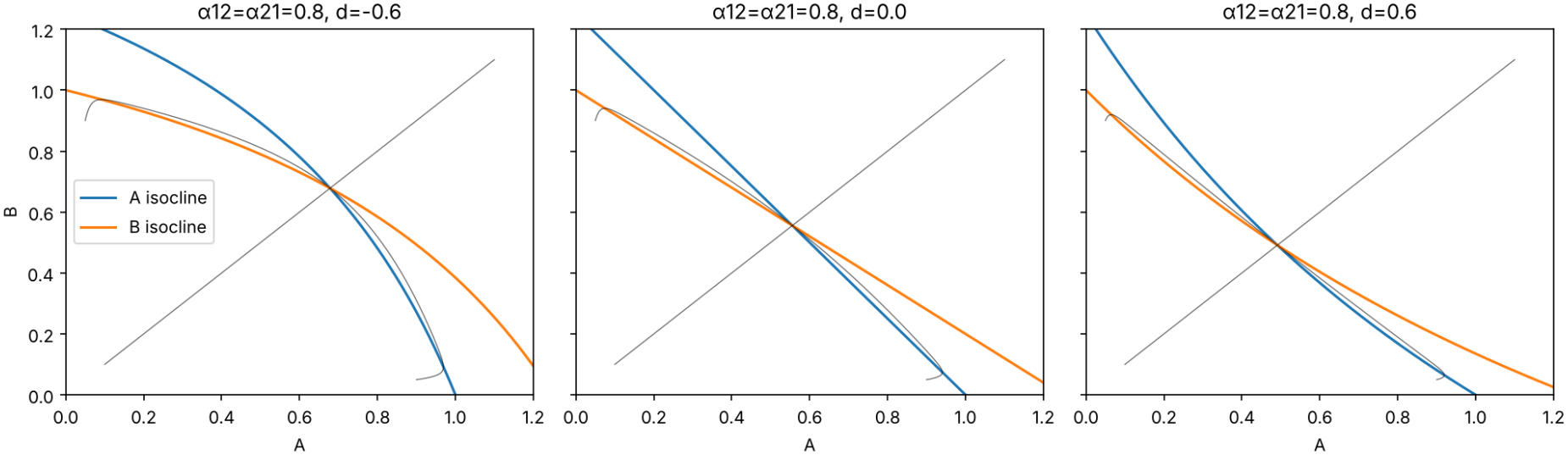
Isoclines and trajectories for *α*_12_ = *α*_21_ = 0.8 and *d* = −0.6, 0 and 0.6. The isoclines become hyperbolae and the coexistence equilibrium moves with *d*.

**Fig. A3.**
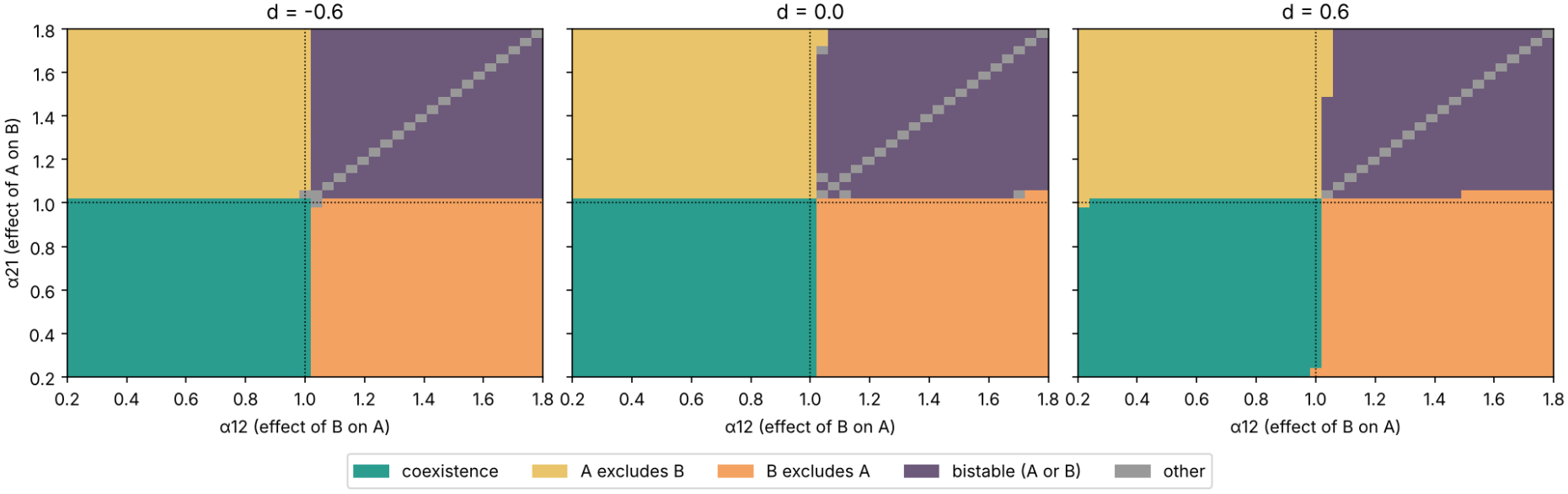
Outcome of competition in the (*α*_12_, *α*_21_) plane for *d* = −0.6, 0 and 0.6 (*r*_*i*_ = *K*_*i*_ = 1, five initial conditions). The regions of coexistence, exclusion and bistability do not change with *d*, as predicted by the invariance of the invasion criteria.

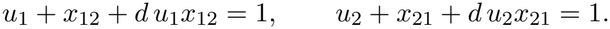

In the symmetric case *K*_1_ = *K*_2_ = *K* and *α*_12_ = *α*_21_ = *α*, the coexistence equilibrium 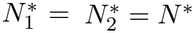 satisfies *d α* (*N*^*∗*^*/K*)^2^ + (1 + *α*) (*N*^*∗*^*/K*) − 1 = 0, so that

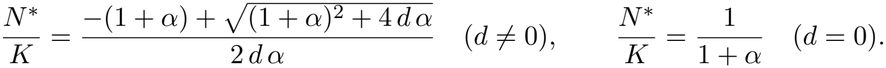

For *α* = 0.8 this gives *N*^*∗*^*/K* = 0.68, 0.56 and 0.49 for *d* = −0.6, 0 and 0.6. The relative yield total of the mixture, 2*N*^*∗*^*/K*, is then 1.36, 1.11 and 0.98: negative *d* increases and positive *d* decreases the total abundance supported by the shared resource. The admissible domain requires 1 + *d u*_*i*_ *>* 0 and 1 + *d x*_*ij*_ *>* 0. Because *u*_*i*_ and *x*_*ij*_ are of order one near equilibrium, this implies approximately *d >* −1, which bounds the profile likelihoods in Figs. 9 and 10.

### A.4 Local stability of the coexistence equilibrium

Let 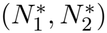 be an interior equilibrium, with 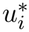 and 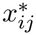 evaluated there. Because the brackets of Eq. (8) vanish at equilibrium, the Jacobian matrix is

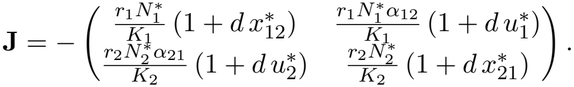

Inside the admissible domain all factors 1 + *d*(·) are positive, so *tr* **J** *<* 0. The equilibrium is locally stable if and only if det **J** *>* 0, that is,

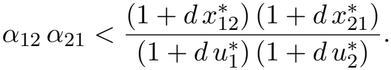

For *d* = 0 this is the classical condition *α*_12_*α*_21_ *<* 1. For *d*≠ 0 the threshold depends on the composition of the equilibrium: the deformation strengthens or weakens stability according to whether interspecific 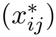 or intraspecific 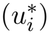 pressure dominates at equilibrium.

### A.5 Why competitive trajectories do not oscillate

Write the Jacobian of Appendix A.4 as

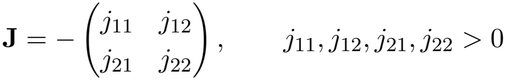

inside the admissible domain. Its eigenvalues are

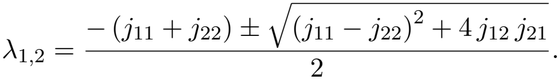

Because *j*_12_*j*_21_ *>* 0, the discriminant is positive and both eigenvalues are real for any *d*. A stable equilibrium of the deformed competition model is therefore a node, never a focus, and trajectories near it do not spiral. The same argument applies at the boundary equilibria, where the Jacobian is triangular. By contrast, in a predator–prey system the off-diagonal elements have opposite signs, *j*_12_*j*_21_ *<* 0, and the eigenvalues can be complex: the equilibrium is then a stable focus, approached through damped oscillations with period 2*π/*|*Imλ*| and amplitude decaying as exp(*Re λ t*) (Box 1; Appendix C).

## Appendix B. Glossary

| Term | Meaning in this paper |
|---|---|
| Additive / non-additive | Whether combined effects equal the sum of the separate effects |
| Deformed sum *x* ⊕<sub>*d*</sub> *y* | *x* + *y* + *d* *xy*; the parameter *d* measures non-additivity |
| Super-/sub-additive | Combined effect larger (*d* > 0) or smaller (*d* < 0) than the sum |
| Isomorphism *φ*<sub>*d*</sub> | A change of scale, ln(1 + *dx*)/*d*, under which the deformed sum becomes an ordinary sum |
| Domain | The values for which 1 + *d* *x* > 0; outside it the model is not defined |
| Survival function *S*<sub>*d*</sub> | Probability of escaping a pressure *x*: (1 + *dx*)<sup>−1/*d*</sup> |
| Functional response | A predator’s intake rate as a function of prey density |
| Attack rate *a*, handling time *h* | Slope of the response at low density; 1/*h* is the maximum intake rate |
| Isocline | Curve in the phase plane along which one population does not change |
| Equilibrium | State in which all populations are constant |
| Invasion growth rate | Per-capita growth rate of a rare species at the equilibrium of its competitor |
| Jacobian matrix | Matrix of the sensitivities of each growth rate to each population, evaluated at a state |
| Eigenvalue | Growth or decay rate of a perturbation; complex values indicate oscillation |
| Node / focus | Equilibrium approached monotonically / through damped oscillations |
| Return time *T*<sub>*R*</sub> | Characteristic time for a small perturbation to decay |
| Transient | The part of a trajectory before it settles near its attractor |
| Limit cycle | Isolated periodic orbit; sustained oscillation of fixed amplitude |
| Hopf bifurcation | Birth of a limit cycle from an equilibrium as a parameter changes |
| Floquet multiplier | Factor by which a perturbation of a cycle changes after one period |
| Period doubling | Bifurcation at which a cycle is replaced by one of twice the period |
| Fold of cycles | Collision and disappearance of a stable and an unstable cycle |
| Lyapunov exponent | Average exponential rate of separation of nearby trajectories; positive in chaos |
| Chaos | Bounded, non-periodic dynamics with sensitive dependence on initial conditions |
| Continuation | Following a solution (equilibrium, cycle) as a parameter changes |
| Profile likelihood | Likelihood of one parameter after optimising all others; used for confidence intervals |
| AIC | Akaike information criterion; lower values indicate better support, penalising extra parameters |

## Appendix C. Worked example: stability of a predator–prey equilibrium

Take Eq. (10) with *r* = 1, *K* = 100, *a* = 0.1, *e* = 0.5, *m* = 1 and *d* = 0.5.

1. **Prey equilibrium**. From *dP/dt* = 0: *e a N*^*∗*^ = *m*, so *N*^*∗*^ = *m/*(*ea*) = 20.
2. **Predator equilibrium**. From *dN/dt* = 0: *u* ⊕_*d*_ *x* = 1 with *u* = *N*^*∗*^*/K* = 0.2 and *x* = *aP*^*∗*^*/r*. Then 0.2 + *x* + 0.5 × 0.2 *x* = 1, so 1.1 *x* = 0.8, *x* = 0.727 and *P*^*∗*^ = 7.27.
3. **Jacobian**. *J*_11_ = −(1 × 20*/*100)(1 + 0.5 × 0.727) = −0.273; *J*_12_ = −0.1 × 20 (1 + 0.5 × 0.2) = −2.2; *J*_21_ = 0.5 × 0.1 × 7.27 = 0.364; *J*_22_ = 0.
4. **Trace and determinant**. *tr* **J** = −0.273 and det **J** = 0.800. The eigenvalues are *λ* = −0.136 ± 0.884 *i*.
5. **Interpretation**. The equilibrium is a stable focus. Populations oscillate with period 2*π/*0.884 = 7.1 time units, and the amplitude halves every ln 2*/*0.136 = 5.1 time units.

The package function dinamica.equilibrio reproduces these numbers.

## Appendix D. Using the software

~~~
import numpy as np
from ecologia_deformada import algebra, modelos, dinamica, ajuste
# 1. The deformed sum and its isomorphism
algebra.soma(0.2, 0.3, d=1.0) # 0.56
algebra.phi(0.56, 1.0) == algebra.phi(0.2, 1.0) + algebra.phi(0.3, 1.0)
# 2. Classify an equilibrium (Appendix C)
p = dict(r=1, K=100, a=0.1, e=0.5, m=1.0, d=0.5)
z, autovalores, rotulo = dinamica.equilibrio(modelos.presa_predador_soma, [20, 5], p)
print(z, autovalores, rotulo) # [20, 7.27], -0.136 ± 0.884i, ‘foco estável
↪ (oscilações amortecidas)’
# 3. Fit a functional response (no prey replacement, trial duration T hours)
densidade = np.array([2, 2, 4, 4, 8, 8, 16, 16]); comidas = np.array([2, 1, 3, 4, 5,
↪ 6, 7, 9])
tabela, livre = ajuste.comparar_formas(densidade, comidas, T=24)
perfil = ajuste.perfil_d(densidade, comidas, T=24, ajuste_livre=livre)
~~~

